# A chromosome-scale reference genome for hexaploid *Psychotria viridis* provides insights into gene retention and DNA methylation during early polyploid evolution

**DOI:** 10.64898/2026.12.29.777345

**Authors:** Vitor Trinca, João Pedro do Carmo Filgueiras, Saura R. Silva, Ana Paula Moraes, Simone Silva dos Santos Lopes, Vitor F. O. Miranda, Francisco Prosdocimi, Alessandro M. Varani

**Affiliations:** Department of Agricultural and Environmental Biotechnology, School of Agricultural and Veterinary Sciences, São Paulo State University (UNESP), Jaboticabal, São Paulo, Brazil; CBioClima - Center for Research on Biodiversity Dynamics and Climate Change, São Paulo State University (UNESP), Rio Claro, 13506-900, Brazil; Department of Biology, School of Agricultural and Veterinary Sciences, São Paulo State University (UNESP), Jaboticabal, São Paulo, Brazil; Institute of Biosciences, São Paulo State University (UNESP), Botucatu, São Paulo, Brazil; Laboratory of Ancestry and Molecular Biology, State University of Paraíba (UEPB), Campina Grande, Paraíba, Brazil; Laboratório de Genômica e Biodiversidade, Instituto de Bioquímica Médica Leopoldo de Meis, Universidade Federal do Rio de Janeiro, Rio de Janeiro, Rio de Janeiro, Brazil

**Keywords:** *Psychotria viridis*, hexaploidy, synteny, fractionation, transposable elements, DNA methylation

## Abstract

*Psychotria viridis* (Rubiaceae) is an Amazonian shrub whose leaves accumulate *N,N*-dimethyltryptamine (DMT), a psychoactive alkaloid used in ayahuasca, a beverage traditionally prepared by Indigenous Amazonian peoples and traditional communities. An autopolyploid origin has been proposed for *P. viridis*, an emerging model for studying how gene retention and DNA methylation vary among homologues following polyploidisation. PacBio HiFi and Omni-C data enabled chromosome-scale assembly of a new accession from southeastern Brazil. The 8.695-Gb assembly (2n = 6x = 66) contained 249,227 predicted genes and achieved 99.8% BUSCO completeness. Of 13,489 anchored *Coffea canephora* genes, 76.66% had exactly one syntenic counterpart on each of the six *P. viridis* homologues. An adapted polyploidy index indicated largely balanced syntenic gene recovery despite local variation in gene content. Molecular dating suggested relatively recent divergence of homologous gene copies. Neither gene trees nor repetitive DNA composition consistently distinguished ancestral subgenomes. Transposable elements (TEs) occupied 68.05% of the assembly, with Athila, Tekay and CRM together accounting for approximately 22%. CRM accumulated in discrete regions at similar relative positions among homologues. Inversions, translocations and duplications exhibited higher TE coverage than syntenic regions, suggesting a potential role for TEs in genome remodelling. On all 66 chromosomes, leaf CpG methylation correlated positively with TE coverage and negatively with gene density. Regional methylation profiles were more similar among homologues than between chromosome groups. These findings suggest recent autopolyploidisation in *P. viridis* and illustrate how extensive structural variation can coexist with conserved ancestral chromosome architecture and largely balanced gene retention during early polyploid evolution.

## Introduction

*Psychotria viridis* (Rubiaceae), commonly known as chacrona, is an Amazonian shrub whose leaves accumulate *N,N*-dimethyltryptamine (DMT), a tryptophan-derived indole alkaloid (Barker, 2018). Indigenous Amazonian peoples have long combined its leaves with stems of the liana *Banisteriopsis caapi* (Malpighiaceae), known as mariri or jagube, to prepare ayahuasca. The beverage is also central to Brazilian religious traditions including União do Vegetal and Santo Daime (Varani et al., 2022). Harmine and harmaline from *B. caapi* inhibit monoamine oxidase, reducing DMT degradation (McKenna et al., 1984).

Recent studies have characterised enzymes involved in DMT biosynthesis in *P. viridis* (Berman et al., 2026) and documented ancient polyploidy and tandem gene duplication in two diploid ethnovarieties of *B. caapi* (Trinca et al., 2026). In a preprint reporting genomes of both species, Qiu et al. (2026) described *P. viridis* as a hexaploid (2n = 6x = 66) consistent with an autopolyploid origin. Their analyses also linked CRM retrotransposons to centromere organisation. An independently sequenced accession allows an assessment of how consistently the six homologues retain ancestral gene order and whether differences in gene recovery concentrate on particular chromosomes.

Inferring the history of a hexaploid requires separating ancient genome duplications from the more recent divergence of corresponding gene copies. Distributions of synonymous substitutions per synonymous site (*Ks*) can distinguish these timescales, although lineage-specific substitution rates and saturation complicate interpretation (Vanneste et al., 2013). Divergence among gene copies may also predate genome multiplication (Doyle and Egan, 2010).

During diploidisation, duplicated genes may be lost preferentially from particular chromosome complements, a process termed biased fractionation (Garsmeur et al., 2014). Such biases can persist despite extensive collinearity and may be associated with differences in gene expression and the emergence of subgenome dominance. Comparing gene retention along corresponding chromosomes can reveal directional differences (Wang et al., 2019). In a hexaploid, each pair can be compared against the four remaining homologues to determine whether the same chromosome consistently retains more syntenic genes across regions and references.

Transposable elements (TEs) contribute to genome expansion and chromosomal restructuring following polyploidisation. Divergence between the initially identical long terminal repeats (LTRs) of an intact retrotransposon provides an estimate of its insertion age (SanMiguel et al., 1998), allowing the timing of retrotransposon accumulation to be compared with that of homologue divergence. DNA methylation contributes to TE silencing and genome stability (Zhang et al., 2018), and methylation patterns vary among angiosperms and genomic compartments (Niederhuth et al., 2016). Homologues may therefore share regional methylation patterns simply because they have similar distributions of genes and TEs. A key question is whether this similarity persists after accounting for local TE coverage and gene density.

To investigate chromosome differentiation during polyploid evolution, the genome of a new *P. viridis* accession cultivated by a União do Vegetal community in Mairiporã, São Paulo State, southeastern Brazil, was sequenced, assembled and annotated at chromosome scale. Cytogenetic and comparative genomic analyses assessed the conservation of ancestral chromosome organisation, structural differentiation and the timing of divergence among homologous gene copies. Gene trees and repetitive sequence composition were examined to evaluate the proposed autopolyploid origin of *P. viridis*. A polyploidy index (P-index) adapted for six homologues was used to investigate whether gene retention was broadly balanced or consistently favoured particular chromosomes. Finally, regional CpG methylation profiles were compared to determine whether epigenomic similarity among homologues could be explained by shared genome composition or persisted after accounting for local variation in TE abundance, gene density and CpG sampling.

## Materials and methods

### Plant material, cytogenetics and sequencing

Leaves of *Psychotria viridis* were collected in 2021 from a clonal population maintained at Núcleo Menino Galante, Centro Espírita Beneficente União do Vegetal, Mairiporã, São Paulo State, southeastern Brazil (23.380562° S, 46.58857° W). The material is documented by voucher JABU3390 and NCBI BioSample SAMN26930853 (Varani et al., 2022).

Chromosomes were counted in root-tip metaphases stained with 2% Giemsa. Nuclear DNA content was estimated by flow cytometry in four individuals, two analysed in triplicate and two in quadruplicate, totalling 14 technical measurements. DNA mass was converted to genome size using 978 Mb per pg (Doležel et al., 2007). As the assembly represents all six homologous chromosome copies, its total length was compared with the estimated somatic DNA content (2C).

High-molecular-weight DNA was extracted from young leaves using a modified CTAB protocol (Doyle and Doyle, 1987). Young leaves were flesh-frozen in liquid nitrogen and incubated in 2% CTAB buffer containing proteinase K, PVP-40 and β-mercaptoethanol at 50 °C for 1 h. Following two chloroform–isoamyl alcohol extractions (24:1), DNA was precipitated with sodium acetate and isopropanol, washed with 70% ethanol and dissolved in TE buffer. DNA purity, concentration and fragment size were assessed using NanoDrop, Qubit HS (Invitrogen) and Femto Pulse (Agilent), respectively.

For PacBio Sequel II sequencing, 10 µg of DNA was sheared to 10–30 kb using a Megaruptor 3 (Diagenode), purified with PB Beads and processed using the SMRTbell Express Template Prep Kit 2.0 (Pacific Biosciences). Libraries were size-selected to 10–25 kb using BluePippin (Sage Science), quantified with Qubit HS and assessed using Femto Pulse. HiFi sequencing was performed in circular consensus sequencing (CCS) mode using five SMRT Cells 8M with 30-h runs. Additional HiFi reads were generated using one PacBio Revio SMRT Cell. All sequencing libraries were generated from material collected from the same individual. Dovetail Omni-C libraries were sequenced on an Illumina NovaSeq 6000 platform in paired-end mode (2 × 150 bp) for chromosome-scale scaffolding.

Total RNA was extracted from the same leaves used for genomic DNA isolation. RNA integrity was assessed using an Agilent 2100 Bioanalyzer, and only samples with an RNA integrity number (RIN) >7 were selected for PacBio Iso-Seq sequencing. Reads were processed using SMRT Link v12.0 (https://isoseq.how/clustering/cli-workflow.html) to generate high-quality transcripts for structural gene annotation.

Frequencies of 21-mers in HiFi reads were estimated with KMC v3.2.4 (Kokot et al., 2017) and FastK v1.2 (https://github.com/thegenemyers/FASTK). The negative binomial mixture model in JCVI (Tang et al., 2024) provided estimates of genome size, repeat content, nucleotide variation and ploidy. Smudgeplot (Ranallo-Benavidez et al., 2020) assessed ploidy from the abundance of 21-mer pairs.

### Assembly, chromosome curation and quality assessment

HiFi reads were independently assembled with hifiasm v0.25.0-r726 (Cheng et al., 2021) and Canu v2.3 (Koren et al., 2017) to facilitate the resolution of highly similar homologous chromosomes. The primary hifiasm assembly used --n-hap 6 to specify six haplotypes and -l 3 for haplotig purging. The complementary Canu assembly was used to identify and recover collapsed or missing regions in the primary assembly.

Omni-C reads were aligned to both contig assemblies using BWA-MEM v0.7.17-r1188 (Li, 2013) following the HapHiC v1.0.7 mapping workflow. Scaffolds generated with YaHS v1.2.2 (Zhou et al., 2023) and HapHiC (Zeng et al., 2024) were compared to assess the consistency of chromosome reconstruction.

All-against-all scaffold alignments were generated with MashMap v3.1.3 (Jain et al., 2018) using -f one-to-one -s 25000. Alignments and custom scripts were used to assess sequence redundancy and delineate chromosomal homology groups. Omni-C contact maps were inspected using Juicebox (Durand et al., 2016) and Juicebox Assembly Tools (Dudchenko et al., 2017). Manual curation integrated chromatin contacts, alignments between assemblies and alternative scaffold configurations, assisted by RagTag v2.1.0 (Alonge et al., 2022) and custom scripts. Contact maps were visualised at 500-kb resolution using Knight–Ruiz (KR) normalisation.

Within each of the 11 homology groups, the six homologous chromosomes were ranked by assembled sequence length, from the longest (A) to the shortest (F). Each operational set (hapA–hapF) comprises one chromosome per group (*x* = 11). Letters were assigned independently of ancestry. A shared letter across groups carries no implication of common parental origin.

Gene-based macrosynteny was visualised with the Python implementation of MCscan in JCVI (Tang et al., 2024). The karyotype module displayed collinear blocks between consecutive sets (A–B through E–F) from the .anchors and .simple files.

Assembly completeness was evaluated with Benchmarking Universal Single-Copy Orthologs (BUSCO) v6.1.0 using the 2,026 orthologous groups in embryophyta_odb12 (Tegenfeldt et al., 2025). Inspector v1.3 (Chen et al., 2021) assessed read alignment and assembly errors for the 66 nuclear pseudomolecules. Merqury v1.3 (Rhie et al., 2020) estimated *k*-mer completeness and consensus quality value (QV) for the complete assembly, including organellar sequences. The LTR Assembly Index (LAI) was calculated separately for each chromosome set (Ou et al., 2018).

### Transposable element annotation, LTR insertion ages and chromosomal distribution

Transposable elements (TEs) were annotated using EDTA-GUI in AnnoTEP mode (Costa et al., 2026) in a single run across all 66 chromosomes. LTR retrotransposons were classified using TEsorter v1.5.1 (Zhang et al., 2022) against REXdb Viridiplantae v4.0 (Neumann et al., 2019). Element counts and masked lengths were obtained from EDTA-GUI summaries generated using RepeatMasker’s ProcessRepeats, which can group fragments of the same element. Masked lengths were expressed as percentages of the nuclear assembly. Annotation records were subsequently partitioned by chromosome and chromosome set (A–F).

Insertion ages of intact *Copia* and *Gypsy* LTR retrotransposons were obtained from the *.pass.list output of LTR_retriever v3.0.5 (Ou and Jiang, 2018) within EDTA-GUI/AnnoTEP (Costa et al., 2026). Positive ages were summarised in millions of years (Ma) by chromosome set and overall, with zero estimates counted separately (Tables S1A,B). The estimates were consistent with Jukes–Cantor correction of LTR divergence (Jukes and Cantor, 1969) and a rate of 1.2 × 10⁻⁸ substitutions per site per year. This rate is approximately 1.8 times the synonymous rate estimated for Rubiaceae (Rai et al., 2021), comparable to the twofold difference between intergenic and synonymous rates in rice (Ma and Bennetzen, 2004). A similar rate of 1.3 × 10⁻⁸ was used for *Coffea* (Salojärvi et al., 2024). Insertion ages are approximate because LTR substitution rates vary (Zuccolo et al., 2010) and the rate has not been calibrated independently in *P. viridis*.

To assess whether intact retrotransposons and other sequences of the same lineage accumulated in similar chromosomal regions, the three most abundant *Gypsy* lineages (Athila, Tekay and CRM) were examined using the complete AnnoTEP GFF3 annotations. Overlapping intervals were merged by lineage and chromosome, and coverage was calculated in non-overlapping 1-Mb windows. These spatial annotations were analysed separately from the filtered ProcessRepeats summaries. Regions of maximum coverage were identified using complete 5-Mb sliding windows with 1-Mb steps, separately for intact elements and the remaining annotated sequences. Overlap between the two peak windows was recorded for each chromosome.

To assess whether retrotransposon distributions were conserved among homologues, peak positions were determined using all annotations of each lineage and expressed as window midpoints relative to chromosome length. Mean absolute differences in peak position were compared between 165 homologous and 1,650 non-homologous chromosome pairs from different chromosome sets. Two-sided tests used 99,999 permutations of homology-group assignments within sets B–F, keeping set A fixed (seed 2352890). *P*-values were Bonferroni-adjusted across the three lineages. Sensitivity analyses used 3- and 10-Mb windows and relative distances to the nearest chromosome end to assess the influence of window size and chromosome orientation.

### Gene prediction and functional annotation

Structural gene annotation used the nuclear assembly soft-masked by EDTA-GUI in AnnoTEP mode. High-quality Iso-Seq transcripts were aligned using minimap2 v2.30-r1287 (Li, 2021) and processed with PASA v2.5.3 (Haas et al., 2003). Genome-guided transcript models and candidate coding regions were generated using StringTie2 v2.2.1 (Kovaka et al., 2019) and TransDecoder v5.7.0 (https://github.com/TransDecoder/TransDecoder), respectively.

Gene predictions were generated with BRAKER3 v3.0.8 (Gabriel et al., 2024) and GALBA v1.0.11 (Brůna et al., 2023). Reference proteins from embryophyta_odb12 (Tegenfeldt et al., 2025) were aligned to the genome using Exonerate v2.4.0 (Slater and Birney, 2005) and miniprot v0.17 (Li, 2023).

Gene predictions, transcript models and protein alignments were integrated with EVidenceModeler (EVM) v2.1.0 (Haas et al., 2008). Prediction and transcript evidence sets with <91% BUSCO completeness were excluded. Weights of 2, 2, 1, 8 and 5 were assigned to BRAKER3, GALBA, TransDecoder, PASA and StringTie2, respectively. Exonerate and miniprot alignments received fixed weights of 4. Two rounds of PASA refinement used Iso-Seq alignments to update exon–intron boundaries, incorporate 5′ and 3′ untranslated regions (UTRs) and identify alternative splice isoforms.

Functional annotations were integrated using Blast2GO Basic v6.0.0 (Conesa et al., 2005), combining BLAST searches (Altschul et al., 1990) against the UniProt plant protein database (The UniProt Consortium, 2021) with eggNOG-mapper v2.1.13 (Cantalapiedra et al., 2021) and InterProScan v5.74-105.0 (Jones et al., 2014). Assignments included protein descriptions, Gene Ontology (GO) terms, Enzyme Commission (EC) numbers, Clusters of Orthologous Groups (COG) categories, conserved domains, carbohydrate-active enzyme (CAZy) classifications and homology identifiers for *Arabidopsis thaliana* (TAIR10) and *Coffea arabica*.

The high-confidence (HQ) annotation excluded models lacking both detectable database similarity and transcriptional evidence. Alternative isoforms were retained in the complete HQ dataset, whereas the primary dataset retained the longest isoform of each gene. Coding sequences (CDSs) were classified as complete when both start and stop codons were present. BUSCO v6.1.0 with embryophyta_odb12 provided an internal assessment of completeness for the full and primary protein sets separately.

Functional annotation coverage was quantified from the GFF3 files of the primary HQ gene sets. Annotations associated with gene and representative transcript records were combined, counting each gene once per category. Coverage was calculated separately for each chromosome set and the combined genome. Genes lacking all five selected assignments (InterPro, Pfam, GO, EC and CAZy) were counted separately. Gene spans were calculated from inclusive GFF3 coordinates.

### Leaf CpG methylation and regional genome composition

CpG methylation was assessed exclusively using PacBio Revio HiFi reads generated from the leaf DNA used for genome sequencing. Reads carrying 5-methylcytosine (5mC) calls generated by Primrose v1.4.0 (Saunders et al., 2022) were aligned to the nuclear assembly using pbmm2 with the CCS preset (Pacific Biosciences, n.d.-b). Site-specific methylation was estimated using aligned_bam_to_cpg_scores from pb-CpG-tools v3.0.0 (Pacific Biosciences, 2025), with model-based pileup, *de novo* CpG identification, minimum coverage of 4× and minimum mapping quality of 1.

CpG representation was estimated as the ratio of observed to reference CpGs. Genome-wide and chromosome-specific methylation levels were calculated as arithmetic means across observed sites. Depth-weighted means, with and without a maximum weight of ten observations per site, were calculated to assess the influence of high-coverage CpGs (≥20×).

Chromosomes were partitioned into non-overlapping 100-kb windows, retaining partial terminal windows. Each window required ≥50 observed CpGs. Mean methylation, TE coverage and gene density were calculated per window. TE coverage was estimated from merged TE annotation intervals after excluding auxiliary records and the class labelled Unknown, and gene density was expressed as genes per megabase using the lower genomic coordinates of gene records in the GFF3 annotation.

Pearson correlations assessed associations between CpG methylation, TE coverage and gene density across genomic windows and within individual chromosomes. Partial correlations were calculated after chromosome-level mean centring and adjustment for mean CpG depth and observed CpG counts. TE coverage and gene density were additionally controlled for in reciprocal analyses to assess their independent associations with methylation. Sensitivity analyses required ≥100 observed CpGs and mean coverage ≥5× per window.

To assess methylation conservation among homologues, 165 homologous and 1,650 non-homologous chromosome pairs from different chromosome sets were compared. Each chromosome was divided into 50 equal-length segments, and regional methylation profiles were obtained by averaging window means within each segment according to window midpoints. Segment means required ≥5 windows, and pairwise correlations required ≥25 shared segments. Chromosome similarity was quantified using absolute differences in mean methylation and Pearson correlations between regional profiles. Two-sided tests used 99,999 permutations of homology-group assignments within sets B–F, holding set A fixed (seed 2352890). Analyses with 25 and 100 segments required ≥5 and ≥3 windows per segment and ≥12 and ≥49 shared segments, respectively. To determine whether methylation similarity persisted after accounting for genome composition and CpG sampling, regional profiles were also compared using methylation residuals from linear regression models incorporating TE coverage, gene density, mean CpG depth and observed CpG counts after chromosome-level centring.

Feature-specific methylation was assessed across gene bodies, exons, introns, CDSs, 5′ and 3′ UTRs, strand-specific 2-kb flanking regions and individual TE intervals. The transcript with the greatest cumulative CDS length was selected per gene. Overlapping intervals within each gene compartment were merged, and ≥5 observed CpGs were required per compartment or TE interval. CpG observations were pooled within each feature class, allowing repeated contributions from overlapping annotations. Five models with uncertain boundaries were excluded from gene density and gene-associated estimates and reinstated in sensitivity analyses. All CpG calls remained eligible for chromosome-wide and TE analyses.

### Comparative genome datasets and collinearity analyses

Comparative analyses used chromosome-associated coding sequences and their corresponding proteins (Table S2A). *Coffea canephora*, *Oldenlandia corymbosa* (Julca et al., 2023) and *Vitis vinifera* (Jaillon et al., 2007) served as references for synonymous divergence, relative-rate correction and molecular dating. The *V. vinifera* annotation v2.1 was obtained from Phytozome v13 (Goodstein et al., 2012). The four-species comparisons used *P. viridis*, *C. canephora* DH200-94 v2.0 (Salojärvi et al., 2024), *Ophiorrhiza pumila* (Rai et al., 2021) and *Catharanthus roseus* (Xu et al., 2023).

Sequences containing ambiguous nucleotides or amino acids, CDSs with lengths not divisible by three, internal stop codons or discrepancies between translated CDSs and annotated proteins were excluded. For intraspecific collinearity analyses, protein similarities were identified using DIAMOND v2.1.9 (Buchfink et al., 2021) in very-sensitive mode (--very-sensitive), with an E-value threshold of 10⁻⁵.

Collinear blocks were identified using WGDI v0.75 (P. Sun et al., 2022) in six within-set and 15 pairwise between-set comparisons of *P. viridis*. Blocks containing ≥5 anchor gene pairs and *P* ≤0.2 were retained. Redundant gene pairs, including mirrored records from self-comparisons, were removed within each comparison.

For each between-set comparison, chromosome correspondence was quantified as the proportion of distinct collinear gene pairs linking chromosomes within the same homology group. The chromosome sharing the largest number of collinear gene pairs with each chromosome in the opposite set was identified. Matches were considered reciprocal when both chromosomes identified each other as their best collinear partner.

### Whole-genome alignment and structural variation

Pairwise whole-genome alignments were generated between the six chromosome sets of *P. viridis* using minimap2 v2.26-r1175 (Li, 2021) with the parameters -ax asm5 -t 32 --eqx. Five comparisons were performed (A–B, B–C, C–D, D–E and E–F), with the first chromosome set in each pair serving as the reference and the second as the query.

Syntenic regions, structural rearrangements and local sequence variants were identified using SyRI v1.8.2 (Goel et al., 2019) and visualised using plotsr v1.2.0 (Goel and Schneeberger, 2022). Annotation counts were summarised by category, and cumulative sequence lengths were calculated separately for the reference and query genomes.

To investigate the association between TEs and structural variation, TE coverage was quantified across syntenic regions, unaligned sequences, inversions, translocations and duplications using custom Python scripts. Overlapping intervals were merged within each category, and TE coverage was expressed as the fraction of bases covered by the TE intervals used for the methylation analysis. Translocations included inverted translocations. Duplications were evaluated on the chromosome carrying the additional copy. For comparisons involving chromosome 10E, TE overlaps were excluded on the 10E side because the aligned and annotated sequences differed in length by 200 bp.

To assess TE enrichment at rearrangement boundaries, mean TE coverage within ±1 kb of both annotated interval boundaries was compared with 100 local controls generated by shifting each rearrangement interval by 10–500 kb in either direction at 10-kb increments along the same chromosome. Both boundaries were required to lie ≥505 kb from chromosome ends. Statistical significance was assessed using 10,000 two-sided randomisations, with a common displacement applied to homologues within each group. *P*-values were adjusted across 658 exploratory contrasts using the Benjamini–Hochberg procedure (Benjamini and Hochberg, 1995). Sensitivity analyses considered alternative breakpoint windows (±100 bp and ±5 kb), minimum rearrangement lengths of 10 and 100 kb and exclusion of the entire chromosome 10 homology group.

### Ancestral karyotype projection and chromosome conservation

The ancestral eudicot karyotype (AEK, seven chromosomes and 9,632 predicted proteins) and ancestral core-eudicot karyotype (ACEK, 21 chromosomes and 26,082 predicted proteins), representing chromosome configurations before and after the ancestral γ whole-genome triplication, respectively, were obtained from the WGDI reference repository (P. Sun et al., 2022). Ancestral proteins were compared with those of *C. roseus*, *C. canephora*, *O. pumila* and *P. viridis* using DIAMOND and WGDI. To account for differences in expected syntenic depth, the WGDI multiple parameter was set to 3 and 18 for AEK comparisons with diploid and hexaploid genomes, respectively, and to 1 and 6 for ACEK comparisons.

For the primary projection, the 21 ACEK chromosomes were grouped into seven ancestral lineages according to their AEK correspondence. Collinear blocks containing ≥5 anchor pairs and *P* ≤0.5 were retained. Following redundant anchor removal, genes were assigned to an ancestral lineage when all retained syntenic matches supported the same lineage.

To delineate chromosomal regions of shared ancestry, consecutive groups of 50 genes were examined along each chromosome. Regions containing at least five genes with unambiguous ancestral assignments were classified when ≥70% of these genes supported the same lineage. Adjacent regions sharing the same ancestry were merged, and physical boundaries were estimated halfway between the midpoints of adjacent genes.

The robustness of ancestral assignments in *P. viridis* was evaluated by varying the WGDI minimum alignment score (80 or 100) and maximum gap (40 or 60 genes). The primary analysis used score = 100 and mg = 40,40. A complementary projection retained the individual identities of all 21 ACEK chromosomes to distinguish the products of the γ triplication (≥10 anchors, *P* ≤0.2).

Ancestral lineage concordance among homologues was assessed using non-redundant syntenic gene pairs from the four-species collinearity analysis. The primary analysis retained pairs with *Ks* ≤0.1 in stringent blocks (≥50 anchor pairs, *P* ≤0.1). Concordance was calculated independently for gene-level and 50-gene window assignments as the proportion of comparable pairs sharing the same ancestral lineage. Genome-wide estimates were weighted by the number of comparable pairs. To assess the robustness of these estimates, analyses were repeated under moderate (≥20 anchors, *P* ≤0.2) and relaxed (≥10 anchors, *P* ≤0.5) filtering criteria and across all valid *Ks* estimates.

Chromosome correspondence between *O. pumila* and *P. viridis* was determined from reciprocal best matches based on the number of distinct syntenic gene pairs under the same block criteria (≥50 anchor pairs, *P* ≤0.1). For visualisation, *P. viridis* homology groups were ordered according to their correspondence with *O. pumila*, preserving the original chromosome identifiers and orientations. Correspondence with *C. canephora* was assessed by counting distinct syntenic pairs per chromosome. For coffee chromosomes 2 and 9, assignments to *O. pumila* chromosomes and *P. viridis* groups were compared at shared coffee gene positions.

### Synonymous divergence and relative timing of genome duplication events

To distinguish recent divergence among homologous chromosomes from ancient genome duplication events, synonymous substitutions per synonymous site (*Ks*) were estimated for collinear gene pairs identified within each of the six *P. viridis* chromosome sets and between all 15 pairs of sets. Estimates were obtained using the NG86 method (Nei and Gojobori, 1986) implemented in PAML yn00 (Yang, 2007) through WGDI. Median *Ks* values were calculated for each collinear block to reduce the influence of extreme estimates. Blocks containing ≥10 anchor pairs and *P* ≤0.2 were retained using tandem = false, ks_area = 0,10, multiple = 1 and homo = −1,1. Identical criteria were applied to intraspecific comparisons of *C. canephora*, *O. corymbosa* and *V. vinifera*.

Block medians from all 21 *P. viridis* comparisons were pooled, and Gaussian curves were fitted separately over *Ks* intervals of 0–0.4 and 1–3 to characterise recent and ancient divergence components, respectively. Reference genome distributions were fitted over *Ks* = 0–3. For visualisation, the amplitude of each *P. viridis* curve was weighted by the fraction of retained blocks in its fitting interval.

To assess the robustness of the recent divergence peak and identify candidate loci for molecular dating, *Ks* was re-estimated for the same anchor pairs using *wgd* v2.0.38 (Chen et al., 2024). Protein sequences were aligned using MAFFT (Katoh and Standley, 2013), converted into codon alignments and analysed by pairwise maximum likelihood using CODEML (Yang, 2007), with runmode = −2, seqtype = 1, CodonFreq = 2, model = 0 and NSsites = 0, estimating both κ and ω.

Each anchor pair was assigned to its first corresponding block, and estimates of 0 < *Ks* < 5 were summarised as block medians. Gaussian mixture models comprising one to four components were fitted to log-transformed block medians and compared using the Bayesian information criterion (BIC). Each fit used 200 initialisations and up to 1,000 expectation–maximisation iterations (seed 2352890). Anchor pairs within the 95% highest-density region of the recent divergence component were selected as candidates for molecular dating.

To account for lineage-specific differences in synonymous substitution rates, orthologous *Ks* distributions were analysed using the relative-rate correction implemented in *wgd*. Single-copy orthologues shared among the four species were analysed under the topology (((*P. viridis*, *O. corymbosa*), *C. canephora*), *V. vinifera*), with 200 bootstrap replicates. Orthologous *Ks* estimates were rescaled to the *P. viridis* lineage. Within-species WGDI distributions retained their original scales.

### Molecular dating of syntenic gene copies

To estimate the divergence times of homologous gene copies in *P. viridis*, ten loci were randomly selected from the recent *Ks* component for each of the 15 pairwise comparisons among chromosome sets. Each locus comprised two syntenic *P. viridis* gene copies, one from each chromosome set, and one orthologue from each of *O. corymbosa*, *C. canephora* and *V. vinifera*. All CDSs were ≥900 nt long. The resulting dataset comprised 150 distinct loci and 750 distinct sequence identifiers (Table S3C).

Molecular dating followed the protein-based workflow of *wgd* using MAFFT alignments (Katoh and Standley, 2013) and MCMCTree in PAML v4.10.10 (Yang, 2007). Analyses employed the LG+Γ model with five rate categories, approximate likelihood and an independent-rates relaxed molecular clock (clock = 2). Individual loci and an unpartitioned concatenation of ten loci per comparison were analysed under the fixed rooted topology ((((*P. viridis*₁, *P. viridis*₂), *O. corymbosa*), *C. canephora*), *V. vinifera*).

To assess sensitivity to calibration choice, two secondary calibrations were evaluated separately using published 95% highest posterior density (HPD) intervals (Wikström et al., 2015, 2016). These corresponded to the divergence between the Psychotrieae and Spermacoceae alliances (PO, 52–67 Ma) and the crown age of Rubiaceae (RUB, 78–96 Ma). Both analyses used soft uniform bounds with 2.5% probability in each tail and a soft maximum root age of 128 Ma. Prior parameters were BDparas = 1 1 0.1 C, rgene_gamma = 2 20 1 and sigma2_gamma = 1 10 1.

Two independent Markov chain Monte Carlo (MCMC) chains were run per analysis, each with 100,000 burn-in iterations followed by 20,000 samples collected at 100-iteration intervals. Prior-only analyses assessed the influence of calibration and model priors on divergence estimates. Convergence was assessed using rank-normalised split R-hat (Vehtari et al., 2021) and effective sample size (ESS), with thresholds of ≤1.01 and ≥200, respectively.

Samples from both chains were pooled to estimate posterior means, medians and 95% HPD intervals. Time estimates were converted from units of 100 million years to Ma.

### Syntenic depth and synonymous divergence among homologous and non-homologous chromosomes

Comparative analyses of *P. viridis*, *C. canephora*, *O. pumila* and *C. roseus* were performed to assess the distribution of syntenic gene copies across the six homologues and distinguish recent homologue divergence from older gene duplications. Protein similarities were identified using DIAMOND BLASTP in sensitive mode (E-value ≤10⁻⁵, maximum of 50 targets per query). Collinear blocks were identified using WGDI with gene-order coordinates, score = 100, grading = 50,40,25 and mg = 40,40.

Syntenic depth was assessed using diploid *C. canephora* as the reference. The WGDI correspondence module retained blocks containing ≥20 anchor pairs (*P* ≤0.2), with at least 50% of anchor pairs exhibiting *Ks* values between 0.3 and 1.2 (tandem_ratio = 0.5, multiple = 1, homo = −1,1). Syntenic depth was defined as the number of distinct *P. viridis* genes anchored to each *C. canephora* gene. Exact 1:6 correspondence required one counterpart on each of the six homologues within a single homology group. Its frequency was calculated among reference genes with at least one syntenic counterpart.

To assess the sensitivity of synonymous divergence estimates to block selection, three filtering criteria were applied, designated relaxed (≥10 anchors, *P* ≤0.5), moderate (≥20 anchors, *P* ≤0.2) and stringent (≥50 anchors, *P* ≤0.1). Redundant gene pairs, reciprocal blocks with identical anchors and intrachromosomal blocks were excluded. Following MAFFT alignment, *Ks* was estimated using YN00 in PAML (Yang and Nielsen, 2000). Non-finite, negative and sentinel values (≥99) were excluded before calculating block medians.

Zero estimates were retained in descriptive statistics, whereas density plots included only positive values. Gaussian smoothing used bin widths of 0.01 and 0.001 and bandwidths of 0.06 and 0.004 for broad and recent divergence distributions, respectively, providing greater resolution at low *Ks*. Relaxed filtering facilitated the recovery of shorter blocks associated with ancient duplications, whereas stringent filtering prioritised extensively conserved blocks among homologues and between species.

### Syntenic gene recovery and the adapted polyploidy index

Syntenic gene recovery was assessed using *C. canephora* as an external reference and individual *P. viridis* homologues as internal references. Conditional recovery was defined as the proportion of evaluable reference genes with detectable syntenic counterparts within supported collinear intervals. Redundant and ambiguous anchors were excluded to prevent multiple counting and uncertain assignments.

Stringent collinear blocks (≥50 anchor pairs, *P* ≤0.1) were retained to prioritise well-supported syntenic relationships. Block-median *Ks* values were restricted to 0.3–1.2 for interspecific comparisons and 0–0.1 for comparisons among homologues. For chromosome-wide recovery estimates and sliding profiles, coffee reference positions required syntenic block support from at least three homologues. Internal recovery was averaged across the five alternative reference homologues. Genome-wide means gave equal weight to each of the 66 chromosomes. Regional recovery was calculated in sliding windows of 100 consecutive coffee genes at 10-gene intervals, requiring ≥80 evaluable positions within supported intervals per homologue. For internal profiles, hapA served as the reference for B–F in 5-Mb windows at 500-kb intervals, truncated at chromosome ends. Each target required ≥30 evaluable genes (≥80% of reference genes) and ≥30 genes in supported intervals (≥80% of evaluable genes). Within-window ranges were calculated only when all six targets for coffee or all five for hapA had estimates.

The polyploidy index (P-index) of Wang et al. (2019) was adapted to assess whether differences in syntenic gene recovery consistently favoured particular homologues across genomic regions and reference chromosomes without assigning parental subgenomes. For each pair of homologues (*i*, *j*), recovery proportions were calculated over reference positions supported and evaluable in both homologues. Following the WGDI implementation (P. Sun et al., 2022), the normalised recovery difference within each non-overlapping window *w* was calculated as follows.

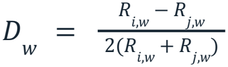

where *R_i,w_* and *R_j,w_* represent recovery proportions in window *w*. Windows with zero recovery in both homologues were excluded. Values above 0.05 favoured homologue *i*, values below −0.05 favoured homologue *j*, and all remaining windows were classified as neutral. Threshold comparisons used the exact integer counts of recovered genes.

Directional asymmetry relative to reference *r* was calculated as follows.

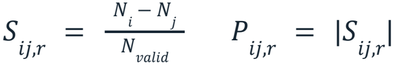

where *N*_i_ and *N*_j_ denote the numbers of windows favouring each homologue and *N*_valid_ includes all valid windows, including neutral ones.

The external P-index used non-overlapping windows of 100 consecutive *C. canephora* genes. Each complete window required ≥80 positions supported and evaluable in both homologues of the pair, without requiring support from a third homologue. Internally, each of the 15 homologue pairs per chromosome group was evaluated against the four remaining homologues, yielding 660 reference-specific comparisons. Internal 5-Mb windows required ≥30 shared evaluable genes and ≥80% shared evaluability. Both reference designs required at least five valid windows per comparison.

To account for reference-dependent changes in the direction of asymmetry, signed scores were averaged across *m* eligible references before calculating the absolute value.

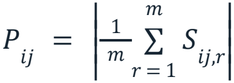

The adapted P-index ranges from 0 to 1, with higher values indicating greater directional asymmetry. External and internal estimates were compared only for chromosome pairs with valid estimates under both reference designs.

Sensitivity analyses combined moderate and stringent block filtering, three window lengths (2.5, 5 and 10 Mb) and three absolute *D* thresholds (0.025, 0.05 and 0.10). Reference dependence was further assessed through a leave-one-reference-out analysis, recalculating each internal pairwise index after sequentially excluding one of the four reference homologues. Given the modified normalisation and reference aggregation, the original diagnostic P-index threshold was not applied. In a separate exploratory comparison of group 8, recovery was calculated independently against *C. canephora*, *O. pumila* and *C. roseus*. Only reference positions within stringent blocks and evaluable in all six homologues were included, without an additional *Ks* filter.

### Gene phylogenies and repetitive sequence composition

Gene phylogenies and repetitive sequence composition were analysed to investigate whether the six homologues of *P. viridis* could be consistently partitioned into distinct ancestral chromosome complements.

Syntenic gene families were selected to include one gene from each of the six *P. viridis* homologues and one orthologue from each of three reference species (*C. canephora*, *O. pumila* and *C. roseus*). Reference genes were required to exhibit unique reciprocal syntenic relationships and direct syntenic correspondence with all six *P. viridis* copies. Protein sequences were aligned using MAFFT L-INS-i and converted into codon alignments using Biopython (Cock et al., 2009). To minimise the influence of missing data, alignment columns required unambiguous codons in at least eight of nine sequences, including at least five *P. viridis* copies. Alignments containing ≥100 codons and ≥70% occupancy per sequence were retained.

Maximum-likelihood gene trees were inferred using IQ-TREE (Minh et al., 2020), with substitution models selected by ModelFinder (Kalyaanamoorthy et al., 2017), and rooted with *C. roseus*. Branch support was assessed using 1,000 SH-like approximate likelihood ratio test (SH-aLRT) replicates (Guindon et al., 2010) and 1,000 ultrafast bootstrap (UFBoot) replicates with tree optimisation (Hoang et al., 2018). Strong support required SH-aLRT ≥80% and UFBoot ≥95%, whereas moderate support required ≥70% and ≥80%, respectively. Monophyly of the six *P. viridis* copies was assessed across all gene families. Within monophyletic families, phylogenetic resolution among homologues was quantified by determining how many of the three internal branches of each unrooted six-copy subtree met the support criteria. At each threshold, the median number of informative nucleotide sites among the six copies was calculated for families with zero, one, two or three supported splits.

To independently assess chromosome differentiation through repetitive DNA composition, SubPhaser v1.2.7 (Jia et al., 2022) was applied using 15-mers with a minimum frequency of 200 and a minimum twofold abundance difference. Chromosome assignment stability was assessed using 1,000 bootstrap replicates with 50% *k*-mer resampling. The distribution of the six inferred clusters across the 11 homology groups was examined to determine whether repetitive sequence composition consistently distinguished homologous chromosomes.

## Results

### Hexaploidy, genome size and chromosome-scale assembly

Chromosome counts, 21-mer frequency distributions and Smudgeplot analysis supported hexaploidy in *P. viridis* (2n = 6x = 66, Fig. 1A–C). Based on 172.62 billion 21-mers, JCVI estimated a genome size of 8.08 Gb at 21.4× coverage, with 57.3% repetitive sequences and a single-nucleotide polymorphism (SNP) rate of 0.96%. Flow cytometry estimated a somatic nuclear DNA content of 9.93 pg (2C), equivalent to 9.71 Gb (Table S2B).

**Figure 1.**
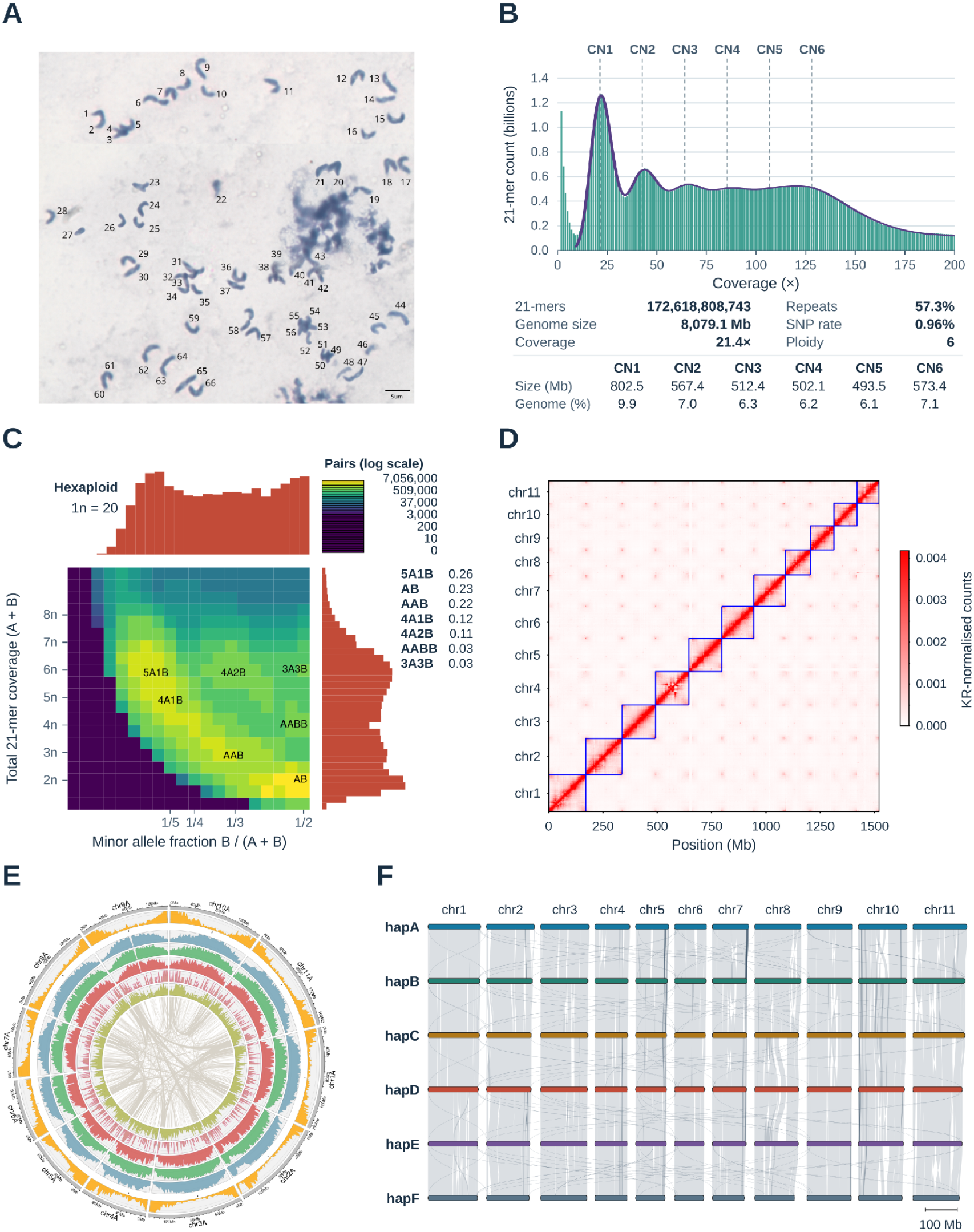
Cytogenetic characterisation, ploidy estimation and chromosome-scale genome assembly of *Psychotria viridis*. **(A)** Composite of eight micrographs of a single root-tip metaphase showing 66 chromosomes (2*n* = 6*x* = 66). Scale bar, 5 µm. **(B)** HiFi 21-mer spectrum fitted in JCVI. Dashed lines mark copy-number classes CN1–CN6. **(C)** Smudgeplot of 21-mer pairs coloured by log abundance, with marginal coverage distributions. **(D)** Knight–Ruiz-normalised Omni-C contact map of chromosome set A at 500-kb resolution. Blue outlines indicate scaffold boundaries. See Fig. S1 and Table S5 for all sets. **(E)** Circular representation of the 11 chromosomes of set A. From inner to outer, tracks represent genes, LTR/*Copia*, LTR/*Gypsy*, LINE, TIR and Helitron elements. Grey links connect intragenomic collinear gene pairs. See Fig. S2 for all sets. **(F)** MCscan macrosynteny across sets A–F. Grey ribbons link collinear blocks between consecutive sets across 11 groups. Scale bar, 100 Mb.

PacBio sequencing generated 12,363,624 HiFi reads totalling 195.04 Gb (22.4× coverage), complemented by approximately 1.23 billion Omni-C read pairs (370.4 Gb). The nuclear assembly comprised 66 pseudomolecules spanning 8.695 Gb, exceeding the 21-mer estimate by 7.6% and representing 89.54% of the cytometric estimate. Scaffold N50 and L50 were 142.79 Mb and 29, respectively, with a GC content of 35.27% (Table 1).

**Table 1.** Assembly and gene annotation of *Psychotria viridis* across six chromosome sets.

| **Assembly metrics** |  |  |  |  |  |  |  |
| **Metric** | **All** | **A** | **B** | **C** | **D** | **E** | **F** |
|---|---|---|---|---|---|---|---|
| Length (Gb) | **8.695** | 1.519 | 1.481 | 1.459 | 1.436 | 1.419 | 1.382 |
| Chromosomes | **66** | 11 | 11 | 11 | 11 | 11 | 11 |
| Longest (Mb) | **170.92** | 170.92 | 165.12 | 164.70 | 159.92 | 157.61 | 157.23 |
| Shortest (Mb) | **92.39** | 101.31 | 99.64 | 97.78 | 94.86 | 93.47 | 92.39 |
| N50 (Mb) | **142.79** | 152.43 | 146.28 | 142.79 | 141.76 | 140.27 | 138.51 |
| L50 | **29** | 5 | 5 | 5 | 5 | 5 | 5 |
| LAI | **—** | 24.45 | 24.79 | 24.99 | 25.13 | 24.80 | 24.80 |
| **High-confidence annotation** |  |  |  |  |  |  |  |
| **Metric** | **All** | **A** | **B** | **C** | **D** | **E** | **F** |
| Genes | **249,227** | 42,866 | 42,529 | 42,037 | 41,883 | 41,089 | 38,823 |
| CDSs, all isoforms | **311,897** | 53,554 | 53,194 | 52,585 | 51,929 | 51,648 | 48,987 |
| Complete CDSs | **310,260** | 53,263 | 52,919 | 52,304 | 51,690 | 51,361 | 48,723 |
| Start only | **602** | 112 | 99 | 108 | 95 | 84 | 104 |
| Stop only | **717** | 123 | 116 | 112 | 106 | 149 | 111 |
| Neither codon | **318** | 56 | 60 | 61 | 38 | 54 | 49 |
| Gene span (bp) | **4,753** | 4,042 | 7,486 | 6,376 | 3,443 | 3,475 | 3,551 |
| CDS length (bp) | **1,122** | 1,124 | 1,119 | 1,121 | 1,108 | 1,129 | 1,133 |
| Exons / transcript | **4.92** | 4.89 | 4.92 | 4.90 | 4.88 | 4.95 | 5.00 |
| Introns / transcript | **3.92** | 3.89 | 3.92 | 3.90 | 3.88 | 3.95 | 4.00 |
| **BUSCO results for predicted proteins (%)** |  |  |  |  |  |  |  |
| **Protein set or class** | **All** | **A** | **B** | **C** | **D** | **E** | **F** |
| All, complete | **99.6** | 98.1 | 97.7 | 97.9 | 95.0 | 97.1 | 95.8 |
| Primary, complete | **99.5** | 98.0 | 97.6 | 97.7 | 94.8 | 96.8 | 95.5 |
| Primary, single | **0.3** | 90.1 | 92.1 | 92.5 | 90.2 | 92.8 | 90.7 |
| Primary, duplicated | **99.2** | 7.8 | 5.6 | 5.2 | 4.6 | 4.0 | 4.8 |
| Primary, fragmented | **0.2** | 1.0 | 0.9 | 0.9 | 1.2 | 1.5 | 1.5 |
| Primary, missing | **0.2** | 1.0 | 1.4 | 1.4 | 4.0 | 1.7 | 3.0 |

All denotes the combined nuclear assembly. Assembly BUSCO completeness was 99.8% (2,022 of 2,026 groups), GC content was 35.27% and the estimated gap fraction was 0.003%. LAI was calculated for individual sets only. N50 and L50 refer to pseudomolecules.
Gene spans, CDS lengths and counts per transcript are means. The full annotation includes five models with uncertain boundaries. Mean spans after their exclusion are given in Table S8C. Complete CDSs have both start and stop codons. The primary set contains one isoform per gene. BUSCO percentages use embryophyta\_odb12. Totals may differ slightly owing to rounding.

Sequence comparisons identified 11 groups of six homologues. Omni-C contact maps and chromosome features are shown for set A (Fig. 1D,E) and all six sets (Figs. S1 and S2). MCscan showed extensive collinearity between corresponding chromosomes in consecutive sets (Fig. 1F). The six chromosome sets ranged from 1.382 to 1.519 Gb (Table S4). Omni-C mapping statistics are reported by set in Table S5.

Assembly completeness reached 99.8%, with 2,022 of 2,026 complete BUSCOs (Table S6). Inspector reported a HiFi read mapping rate of 99.0%, a mean alignment depth of 22.21× and a quality value (QV) of 48.48, identifying 154 putative structural and 30,554 small-scale assembly errors. Merqury estimated a consensus QV of 66.61 and 97.41% *k*-mer completeness for the assembly including organellar sequences (Tables S7A,B).

LAI values ranged from 24.45 to 25.13 across chromosome sets (mean 24.83, Tables 1 and S7A). All six sets exceeded the threshold of 20 proposed by Ou et al. (2018) for gold-quality assemblies of LTR-rich regions.

### Gene prediction, alternative isoforms and functional annotation

PacBio Iso-Seq generated 173,690 high-quality transcripts from 2,627,629 reads. The HQ annotation comprised 249,227 protein-coding genes and 311,897 CDSs, including alternative isoforms, of which 310,260 (99.48%) contained both start and stop codons. Gene counts ranged from 38,823 to 42,866 per chromosome set (mean 41,538), with mean CDS lengths of 1,108–1,133 bp (Tables 1 and S8A–C).

BUSCO completeness reached 99.6% for the complete protein dataset and 99.5% after retaining one representative isoform per gene. In the combined hexaploid proteome, 99.2% of BUSCO groups were duplicated, consistent with the recovery of the multiple gene copies expected in a hexaploid. Primary protein sets from individual chromosome sets exhibited 94.8–98.0% completeness, with only 4.0–7.8% duplicated BUSCOs (Tables 1 and S6).

Of the 249,227 predicted *P. viridis* genes, 239,154 (95.96%) received at least one InterPro, Pfam, GO, EC or CAZy annotation. Pfam domains and InterPro signatures were identified in 91.67% and 83.08% of genes, respectively. COG categories, GO terms and EC numbers were assigned to 93.28%, 66.35% and 20.78% of genes, respectively. In total, 5,342 genes (2.14%) were assigned to CAZy families. Putative homologues in *Coffea arabica* and *Arabidopsis thaliana* were identified for 39.79% and 28.27% of *P. viridis* genes, respectively (Table 2).

**Table 2.** Functional annotation of high-confidence genes in *Psychotria viridis*.

| **Annotation** | **All** | **A** | **B** | **C** | **D** | **E** | **F** |
|---|---|---|---|---|---|---|---|
| HQ genes | **249,227** | 42,866 | 42,529 | 42,037 | 41,883 | 41,089 | 38,823 |
| InterPro | **207,051<br>(83.08)** | 35,638<br>(83.14) | 35,231<br>(82.84) | 34,833<br>(82.86) | 34,532<br>(82.45) | 34,355<br>(83.61) | 32,462<br>(83.62) |
| Pfam | **228,475<br>(91.67)** | 39,261<br>(91.59) | 39,065<br>(91.85) | 38,520<br>(91.63) | 38,382<br>(91.64) | 37,711<br>(91.78) | 35,536<br>(91.53) |
| InterPro or Pfam | **237,158<br>(95.16)** | 40,788<br>(95.15) | 40,533<br>(95.31) | 39,963<br>(95.07) | 39,837<br>(95.11) | 39,121<br>(95.21) | 36,916<br>(95.09) |
| GO | **165,366<br>(66.35)** | 28,528<br>(66.55) | 28,053<br>(65.96) | 27,828<br>(66.20) | 27,430<br>(65.49) | 27,581<br>(67.13) | 25,946<br>(66.83) |
| CAZy | **5,342<br>(2.14)** | 921<br>(2.15) | 913<br>(2.15) | 894<br>(2.13) | 869<br>(2.07) | 914<br>(2.22) | 831<br>(2.14) |
| EC | **51,785<br>(20.78)** | 8,939<br>(20.85) | 8,664<br>(20.37) | 8,743<br>(20.80) | 8,672<br>(20.71) | 8,584<br>(20.89) | 8,183<br>(21.08) |
| COG | **232,472<br>(93.28)** | 39,929<br>(93.15) | 39,857<br>(93.72) | 39,285<br>(93.45) | 38,918<br>(92.92) | 38,321<br>(93.26) | 36,162<br>(93.15) |
| *A. thaliana* (TAIR10) | **70,457<br>(28.27)** | 12,154<br>(28.35) | 11,722<br>(27.56) | 11,855<br>(28.20) | 11,556<br>(27.59) | 11,734<br>(28.56) | 11,436<br>(29.46) |
| *Coffea arabica* | **99,179<br>(39.79)** | 17,205<br>(40.14) | 16,535<br>(38.88) | 16,609<br>(39.51) | 16,196<br>(38.67) | 16,476<br>(40.10) | 16,158<br>(41.62) |
| None of five categories | **10,073<br>(4.04)** | 1,740<br>(4.06) | 1,658<br>(3.90) | 1,734<br>(4.12) | 1,718<br>(4.10) | 1,644<br>(4.00) | 1,579<br>(4.07) |

Cells give the number of genes and, in parentheses, the percentage of high-confidence (HQ) genes in the corresponding column. Each gene was counted once per category using the union of attributes on the gene and primary transcript records. Categories overlap.
The five selected categories were InterPro, Pfam, Gene Ontology (GO), Enzyme Commission (EC) and carbohydrate-active enzymes (CAZy). Absence of all five does not rule out a description, homology or another annotation. COG denotes Clusters of Orthologous Groups. Arabidopsis and coffee entries refer to recorded homology identifiers.

### Transposable element composition, LTR insertion ages and chromosomal distribution

Transposable elements occupied 5.92 Gb (68.05%) of the genome assembly. *Gypsy* (25.60%) and *Copia* (12.40%) retrotransposons, together with non-autonomous LTR derivatives (15.49%), accounted for 53.49% of the assembly. Class II elements covered 6.26% of the assembly. Terminal inverted repeat (TIR) elements, including miniature inverted-repeat transposable elements (MITEs), accounted for 5.85% and Helitrons for 0.41% (Fig. 2A and Tables S9 and S10).

**Figure 2.**
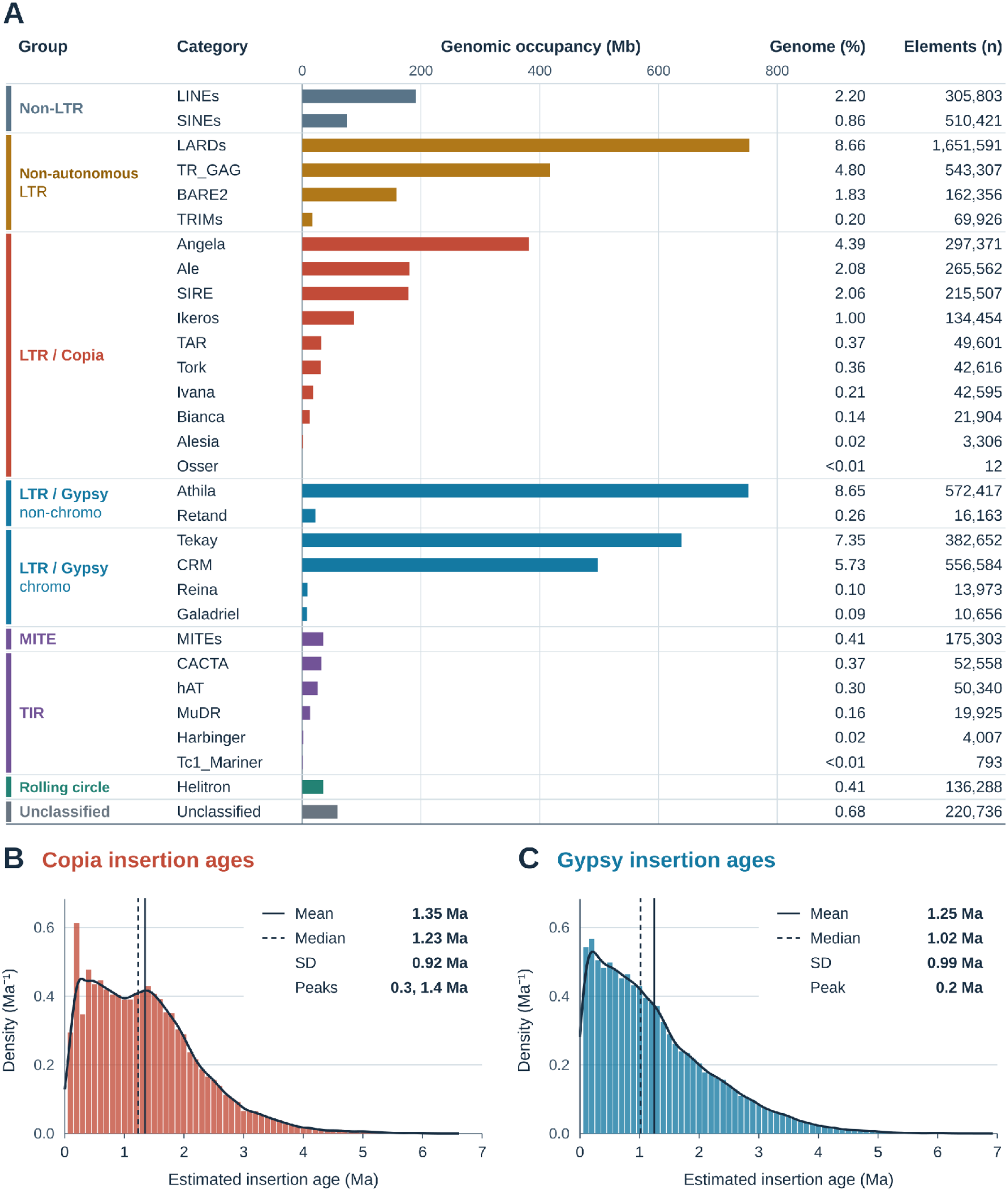
Transposable elements and estimated insertion ages of intact LTR retrotransposons in *Psychotria viridis*. **(A)** Masked span, percentage of the nuclear assembly and ProcessRepeats counts for selected TE categories. Unassigned *Copia*, *Gypsy*, class I and TIR fractions are omitted from the plot. Complete totals are given in Tables S9 and S10. **(B)** *Copia* (*n* = 32,822) and **(C)** *Gypsy* (*n* = 55,645) insertion ages. Solid and dashed lines mark means and medians, respectively. Bars show 0.1-Ma bins starting at 0.05 Ma. Densities and summary statistics include all positive ages, including those below 0.05 Ma (Tables S1A,B).

Athila (8.65%), Tekay (7.35%) and CRM (5.73%) were the most abundant *Gypsy* lineages, collectively occupying 21.73% of the assembly. Angela (4.39%), Ale (2.08%) and SIRE (2.06%) predominated among *Copia* elements. Large retrotransposon derivatives (LARDs) were the most abundant non-autonomous LTR derivatives, accounting for 8.66% of the assembly (Fig. 2A and Table S10).

Among intact LTR retrotransposons with positive age estimates, *Copia* (*n* = 32,822) exhibited a median insertion age of 1.23 Ma (mean ± SD, 1.35 ± 0.92 Ma), with peaks near 0.3 and 1.4 Ma. *Gypsy* (*n* = 55,645) exhibited a median insertion age of 1.02 Ma (1.25 ± 0.99 Ma), with a prominent peak near 0.2 Ma (Fig. 2B,C and Tables S1A,B).

CRM exhibited distinct regions of high coverage across all 11 homology groups, whereas Tekay and Athila were more broadly distributed along chromosomes (Fig. 3). Intact CRM elements and the remaining CRM sequences exhibited a consistent pattern of regional accumulation, with overlapping peak coverage windows on 64 of 66 chromosomes (96.97%), including 38 with identical peak windows. Conversely, peak coverage windows overlapped on only 16 chromosomes (24.24%) for Tekay and two (3.03%) for Athila, indicating that intact elements and the remaining sequences of these lineages generally reached maximum abundance in different chromosomal regions (Fig. S3A and Table S11A).

**Figure 3.**
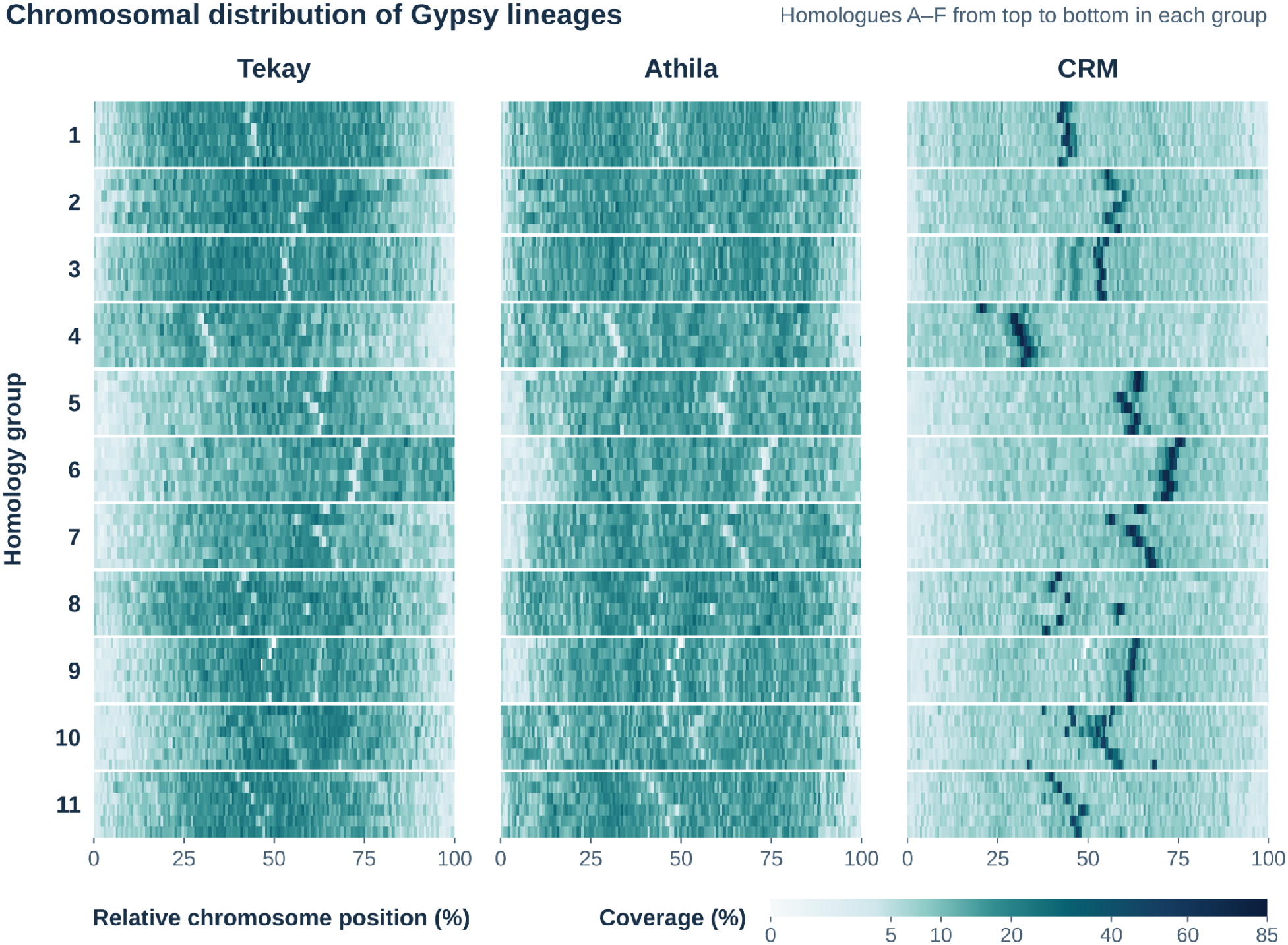
Chromosomal distribution of the three most abundant *Gypsy* retrotransposon lineages in *Psychotria viridis*. Colour indicates the percentage of each 1-Mb window covered by Tekay, Athila or CRM. Shorter terminal windows are included. Positions are expressed as percentages of chromosome length in the assembly orientation. Within each homology group, the six rows represent homologues A–F from top to bottom. The colour scale is square-root transformed and labelled in percentages.

The chromosomal positions of peak coverage were significantly more conserved among homologous than non-homologous chromosomes for all three lineages (adjusted permutation *P* < 0.001). CRM exhibited the lowest positional variation among homologues, with a mean absolute difference of 3.29 percentage points of chromosome length, compared with 14.44 among non-homologous chromosomes. Tekay and Athila exhibited greater positional variation among homologues (9.27 and 14.31 percentage points, respectively). The greater similarity among homologues persisted across alternative window sizes and after accounting for chromosome orientation (Fig. S3B and Tables S11B,C).

### Conservation and genomic distribution of leaf CpG methylation

PacBio Revio sequencing yielded methylation estimates for 56.79 million CpG sites at a mean depth of 5.15×, representing approximately 35% of the reference CpG count. Mean leaf CpG methylation was 83.88% across observed sites, ranging from 80.47% to 86.64% among chromosomes (Fig. 4A, Fig. S4A–C and Table S12A).

**Figure 4.**
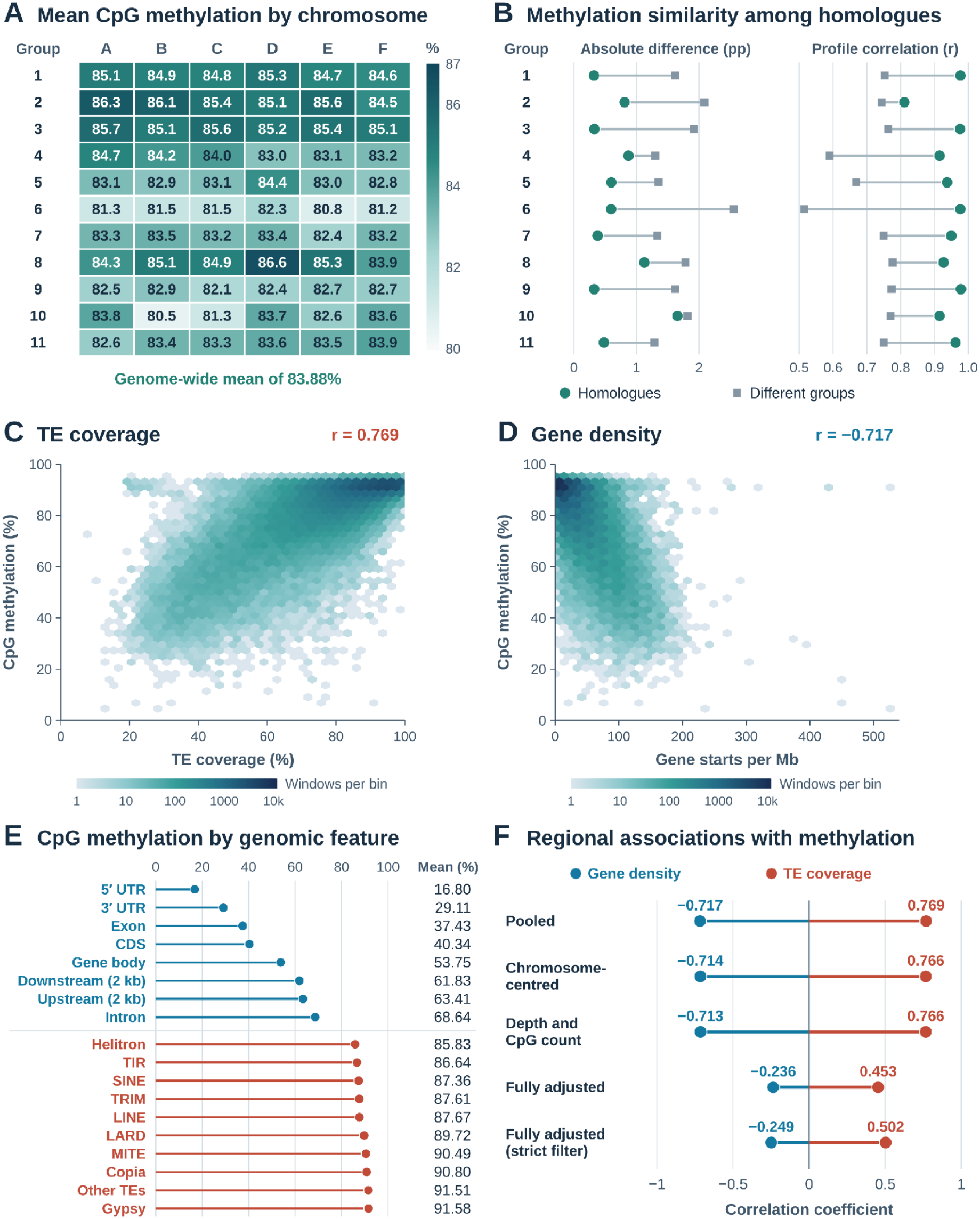
Leaf CpG methylation in *Psychotria viridis*. **(A)** Mean methylation by chromosome. **(B)** Mean absolute differences in chromosome means (percentage points, pp) and correlations between profiles across 50 equal-length segments. Green circles denote homologues and grey squares denote cross-set pairs from different groups. **(C,D)** Methylation in relation to TE coverage and gene density across 82,648 windows of 100 kb. Colour indicates window count on a logarithmic scale. **(E)** Mean methylation by feature class (≥5 CpGs per gene compartment or TE interval). **(F)** Correlations before and after chromosome centring and adjustment for CpG depth and count. Full models also adjust for the other genomic variable. Strict filters required ≥100 CpGs and mean depth ≥5×. Five models were excluded from gene density and gene-associated summaries (Table S12C).

Across all 11 homology groups, homologous chromosomes exhibited similar methylation levels and a conserved distribution of regions with higher and lower methylation along their length. Mean methylation differed by 0.68 percentage points between homologues and 1.70 between chromosomes from different groups. Regional methylation profiles were also more strongly correlated among homologues (mean *r* = 0.939 versus 0.714, permutation *P* < 0.001 for both comparisons). The greater similarity of regional profiles persisted in ten of the 11 groups after accounting for TE coverage, gene density, CpG depth and observed CpG counts (Fig. 4B and Tables 3B and S12E).

On all 66 chromosomes, CpG methylation was higher in TE-rich regions and lower in gene-rich regions. Across 100-kb windows, the correlations with TE coverage and gene density were *r* = 0.769 and *r* = −0.717, respectively (Fig. 4C,D). After adjustment for CpG depth, observed CpG counts and the other genomic variable, methylation remained more strongly associated with TE coverage than with gene density (partial *r* = 0.453 and −0.236, respectively). Both associations persisted under stricter coverage criteria (Fig. 4F and Table 3A).

**Table 3.**
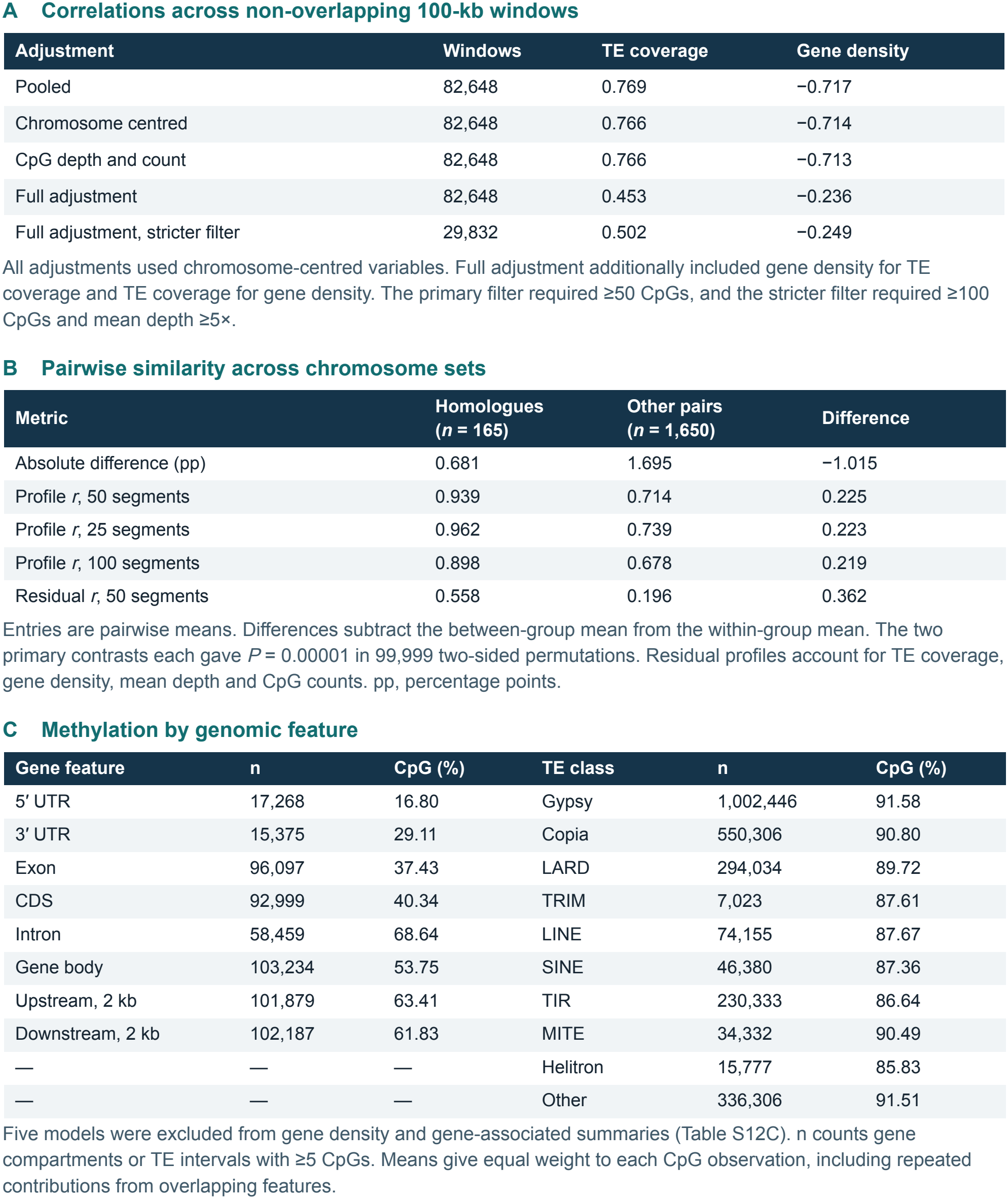
Leaf CpG methylation, genome composition and similarity among homologues of *Psychotria viridis*.

| **A Correlations across non-overlapping 100-kb windows** |  |  |  |  |  |
| **Adjustment** | **Windows** | **TE coverage** | **Gene density** |  |  |
|---|---|---|---|---|---|
| Pooled | 82,648 | 0.769 | −0.717 |  |  |
| Chromosome centred | 82,648 | 0.766 | −0.714 |  |  |
| CpG depth and count | 82,648 | 0.766 | −0.713 |  |  |
| Full adjustment | 82,648 | 0.453 | −0.236 |  |  |
| Full adjustment, stricter filter | 29,832 | 0.502 | −0.249 |  |  |
| **B Pairwise similarity across chromosome sets** |  |  |  |  |  |
| **Metric** | **Homologues<br>(*n* = 165)** | **Other pairs<br>(*n* = 1,650)** | **Difference** |  |  |
| Absolute difference (pp) | 0.681 | 1.695 | −1.015 |  |  |
| Profile *r*, 50 segments | 0.939 | 0.714 | 0.225 |  |  |
| Profile *r*, 25 segments | 0.962 | 0.739 | 0.223 |  |  |
| Profile *r*, 100 segments | 0.898 | 0.678 | 0.219 |  |  |
| Residual *r*, 50 segments | 0.558 | 0.196 | 0.362 |  |  |
| **C Methylation by genomic feature** |  |  |  |  |  |
| **Gene feature** | **n** | **CpG (%)** | **TE class** | **n** | **CpG (%)** |
| 5′ UTR | 17,268 | 16.80 | Gypsy | 1,002,446 | 91.58 |
| 3′ UTR | 15,375 | 29.11 | Copia | 550,306 | 90.80 |
| Exon | 96,097 | 37.43 | LARD | 294,034 | 89.72 |
| CDS | 92,999 | 40.34 | TRIM | 7,023 | 87.61 |
| Intron | 58,459 | 68.64 | LINE | 74,155 | 87.67 |
| Gene body | 103,234 | 53.75 | SINE | 46,380 | 87.36 |
| Upstream, 2 kb | 101,879 | 63.41 | TIR | 230,333 | 86.64 |
| Downstream, 2 kb | 102,187 | 61.83 | MITE | 34,332 | 90.49 |
| — | — | — | Helitron | 15,777 | 85.83 |
| — | — | — | Other | 336,306 | 91.51 |

All adjustments used chromosome-centred variables. Full adjustment additionally included gene density for TE coverage and TE coverage for gene density. The primary filter required ≥50 CpGs, and the stricter filter required ≥100 CpGs and mean depth ≥5×.
Entries are pairwise means. Differences subtract the between-group mean from the within-group mean. The two primary contrasts each gave *P* = 0.00001 in 99,999 two-sided permutations. Residual profiles account for TE coverage, gene density, mean depth and CpG counts. pp, percentage points.
Five models were excluded from gene density and gene-associated summaries (Table S12C). n counts gene compartments or TE intervals with ≥5 CpGs. Means give equal weight to each CpG observation, including repeated contributions from overlapping features.

CpG methylation differed markedly among genomic features. All TE classes exhibited higher mean methylation (85.83–91.58%) than gene bodies (53.75%). Among the major LTR retrotransposon superfamilies, *Gypsy* and *Copia* exhibited mean CpG methylation levels of 91.58% and 90.80%, respectively. Within genes, introns were more heavily methylated than coding sequences (68.64% versus 40.34%), whereas the lowest methylation levels occurred in the 5′ and 3′ UTRs (16.80% and 29.11%, respectively) (Fig. 4E and Tables 3C and S12B–D).

### Chromosome collinearity and structural variation among homologues

WGDI extended the comparison of gene order to all 15 pairs of chromosome sets. Across these comparisons, 90.2–92.4% of collinear gene pairs linked chromosomes within the same homology group. In all 165 homologue pairs, each chromosome was the other’s closest match by collinear gene count (Tables S13A–C).

Despite this conservation of gene order, whole-genome alignments revealed substantial structural variation across all 11 homology groups (Fig. 5). Across the five consecutive chromosome-set comparisons, syntenic regions accounted for 45.3–46.8% of the reference sequence, whereas 40.2–45.7% remained unaligned (Tables S4 and S14A,B).

**Figure 5.**
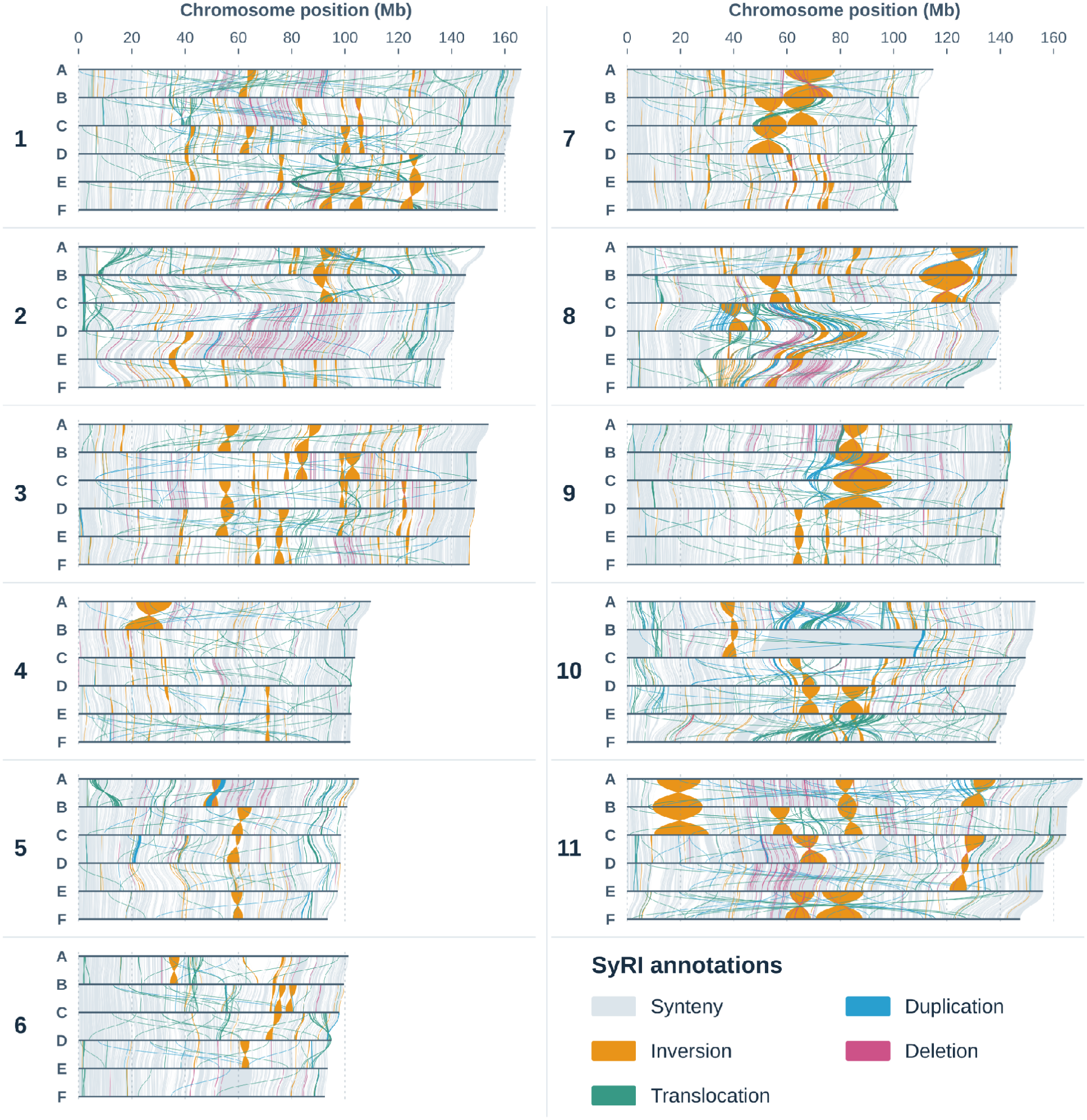
Whole-genome synteny and structural variation among homologous chromosomes of *Psychotria viridis*. The 66 chromosomes are arranged into 11 homology groups, with the six homologues (A–F) displayed from top to bottom within each group. Connections represent pairwise whole-genome alignments between consecutive chromosome sets (A–B through E–F). Grey, orange, green, blue and magenta indicate syntenic regions, inversions, translocations, duplications and deletions, respectively, as classified by SyRI and visualised using plotsr. Chromosome positions are expressed in megabases (Mb) on a common physical scale.

Translocations were the most frequent rearrangements, although inversions collectively spanned 2.2–4.9 times as much reference DNA. Particularly large inversions were observed between chromosomes 8B and 8C and between 9C and 9D (Fig. 5 and Table S14B).

Structural variation was associated with differences in TE abundance. Unaligned regions contained a greater proportion of TEs than syntenic regions (84.84% versus 74.90% of the respective reference intervals). TE coverage was also higher within inversions (87.52%), translocations (85.42%) and duplications (88.86%) (Fig. S5A and Table S14C).

TE distribution at rearrangement boundaries varied with rearrangement type and size. Compared with neighbouring regions on the same chromosome, TE coverage within ±1 kb of rearrangement boundaries was higher for translocations and duplications but lower for inversions (adjusted *P* < 0.001). When all sizes were pooled, Tekay coverage was higher near translocation and duplication boundaries in all five comparisons. For translocations and duplications ≥100 kb, total TE coverage was lower near the boundaries than in neighbouring regions (Fig. S5B and Tables S14D,E).

### Conservation of ancestral chromosome organisation

Ancestral karyotype reconstruction revealed extensive conservation of chromosome segments derived from the seven ancestral eudicot lineages across the four Gentianales species (Fig. 6). In *P. viridis*, these segments encompassed 75.88% of annotated gene positions and 60.30% of the physical assembly length (Tables S15A–C). These estimates were robust to alternative alignment parameters, with gene-order coverage ranging from 75.84% to 76.38% (Table S15G).

**Figure 6.**
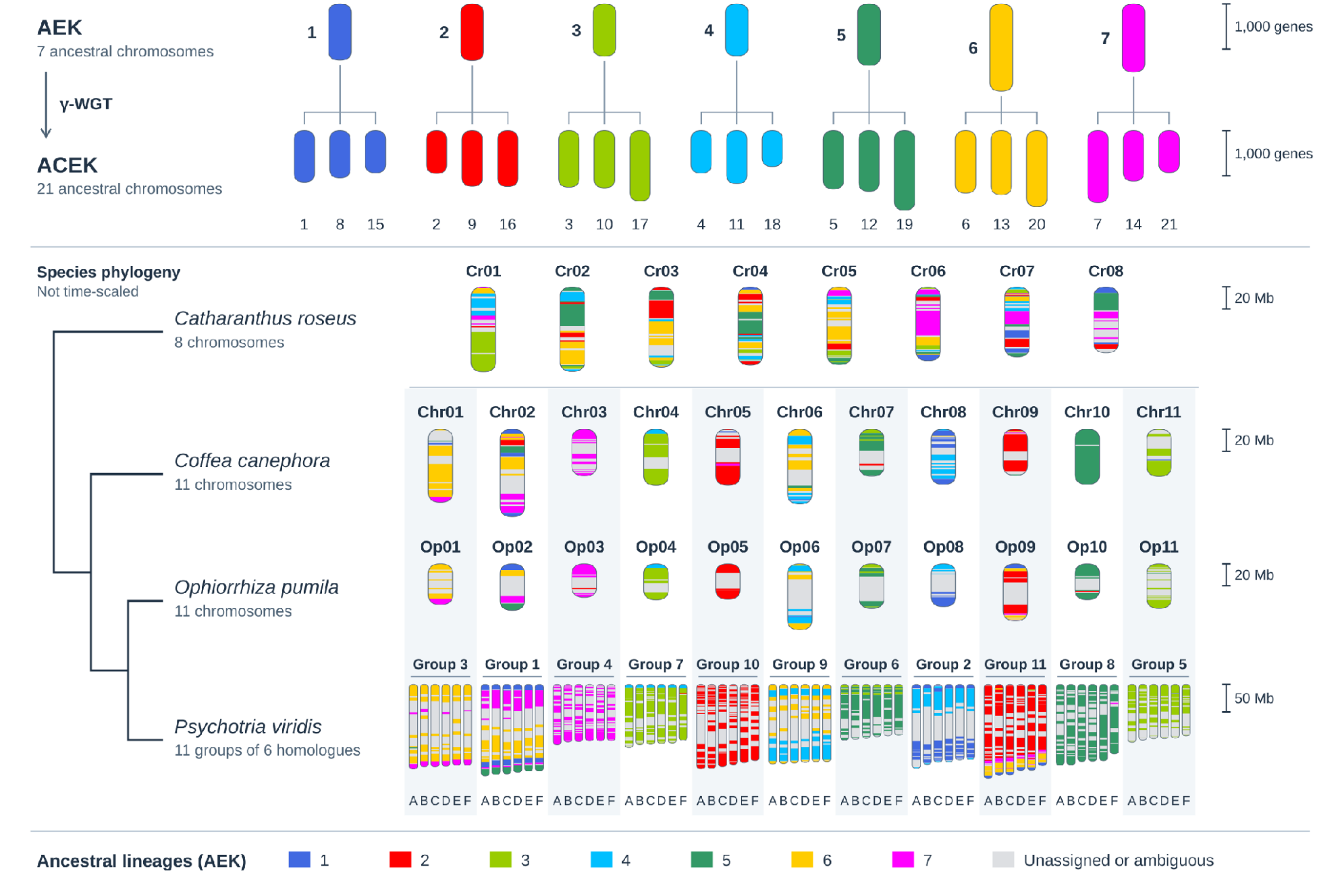
Ancestral chromosome organisation and conservation in Gentianales. The ancestral eudicot karyotype (AEK, seven chromosomes) and ancestral core-eudicot karyotype (ACEK, 21 chromosomes) represent reconstructed chromosome configurations before and after the ancestral γ whole-genome triplication (γ-WGT), respectively. Colours distinguish the seven ancestral chromosome lineages and their inferred contributions to the modern genomes of *Catharanthus roseus*, *Coffea canephora*, *Ophiorrhiza pumila* and *Psychotria viridis*. Ancestral assignments were inferred from collinear gene pairs and summarised in non-overlapping windows of 50 genes. Grey regions represent ambiguous or unassigned intervals. The 66 chromosomes of *P. viridis* are arranged into 11 homology groups, each comprising six homologues (A–F). Groups are ordered by their strongest reciprocal correspondence with *O. pumila*, retaining the original *P. viridis* identifiers. A shared column does not imply exclusive correspondence with a single coffee chromosome. Ancestral chromosome lengths are scaled by gene number, whereas modern chromosomes are scaled by physical length, as indicated. The species phylogeny represents evolutionary relationships and is not time-scaled.

The 11 chromosomes of *O. pumila* exhibited a nearly one-to-one correspondence with the 11 homology groups of *P. viridis*. Of the 70,427 syntenic gene pairs identified within well-supported collinear blocks, 99.89% linked corresponding chromosomes (Fig. 6). A distinct pattern was observed for chromosome 2 of *C. canephora*, which shared extensive synteny with two separate chromosome groups in *P. viridis*. Of 15,331 syntenic gene pairs, 8,256 involved group 1 and 7,004 involved group 11, corresponding to chromosomes 2 and 9 of *O. pumila*, respectively (Tables S15H,I).

Ancestral chromosome organisation was also highly conserved among the six homologues of *P. viridis*. Of 357,377 syntenic gene pairs with low synonymous divergence (*Ks* ≤0.1), 166,175 had ancestral assignments for both genes. The two genes shared the same ancestral lineage in 99.98% of these pairs. Extending the analysis to 50-gene windows increased the number of comparable pairs to 278,969 while maintaining 99.63% concordance (Tables S15D–F).

### Synonymous divergence and molecular dating of homologous gene copies

The distribution of median *Ks* values across 3,104 collinear blocks in *P. viridis* showed two distinct peaks. The older peak (*Ks* = 2.0708), also evident in *C. canephora*, *O. corymbosa* and *V. vinifera*, was consistent with the retention of duplicated genes from the ancestral γ whole-genome triplication shared by core eudicots (Fig. 7A). The recent peak (*Ks* = 0.0203) primarily reflected divergence between chromosome sets. Between-set comparisons accounted for 97.0% of blocks with *Ks* between 0 and 0.4 (Fig. 7B and Tables S16A,B).

**Figure 7.**
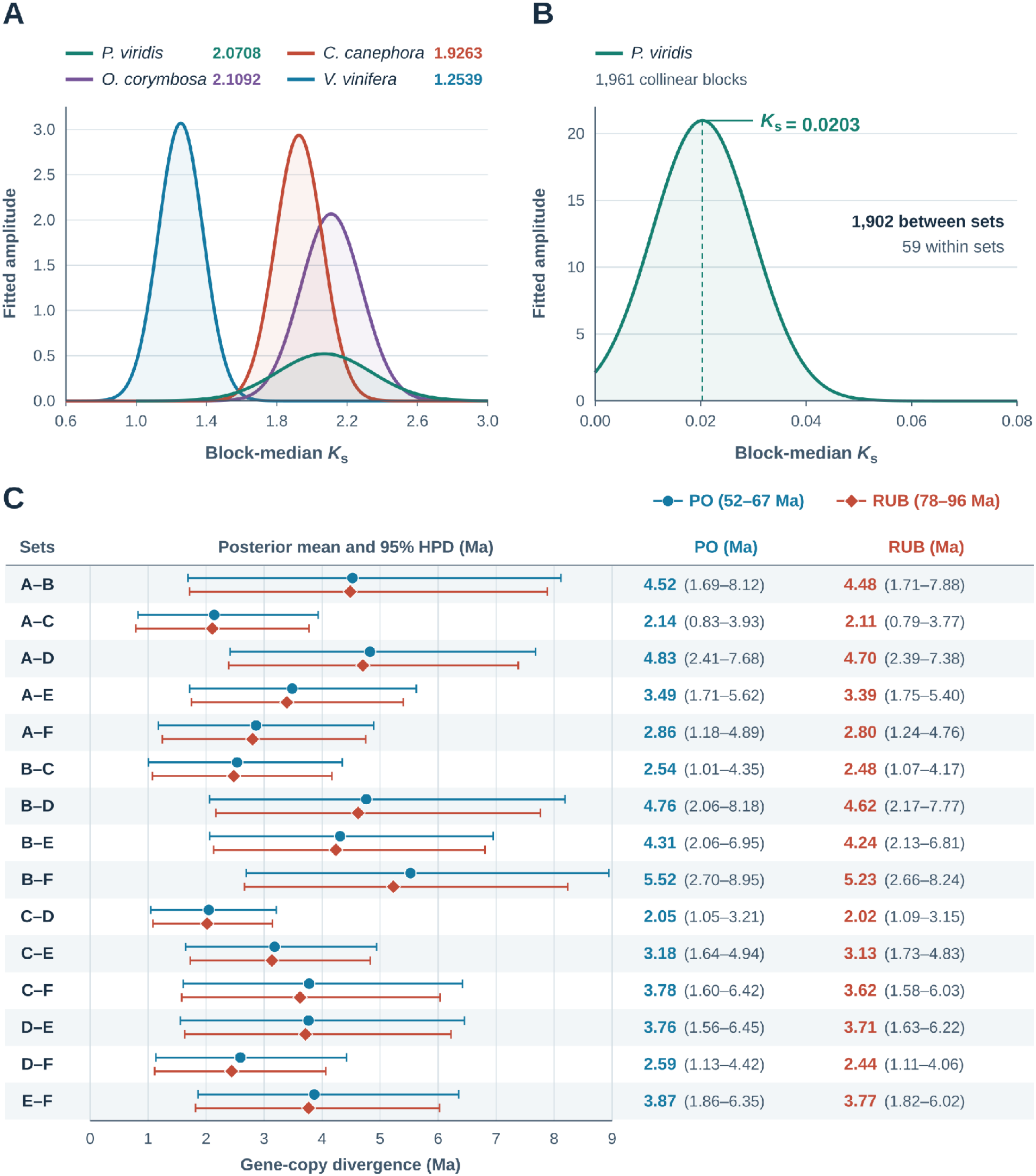
Synonymous divergence and molecular dating of homologous gene copies in *Psychotria viridis*. **(A)** Gaussian fits to the older components of block-median synonymous divergence (*Ks*) distributions in *P. viridis*, *Coffea canephora*, *Oldenlandia corymbosa* and *Vitis vinifera*. Values indicate fitted peak centres. **(B)** Fitted recent divergence component in *P. viridis*. The dashed line indicates the fitted peak centre. Amplitudes for *P. viridis* were weighted by the proportion of retained blocks within each fitting interval. **(C)** Bayesian divergence time estimates for the 15 pairwise comparisons among chromosome sets A–F, based on ten distinct loci per comparison. Circles and diamonds represent posterior means under the Psychotrieae–Spermacoceae alliance calibration (PO, 52–67 Ma) and Rubiaceae crown calibration (RUB, 78–96 Ma), respectively. Horizontal bars indicate 95% highest posterior density (HPD) intervals. Estimates represent divergence times of selected homologous gene copies.

The recent divergence peak was consistently recovered using two alternative estimation methods, CODEML (*Ks* = 0.0187) and YN00 (*Ks* = 0.0185) (Fig. S6 and Tables S17A–D). Under relaxed filtering, YN00 also identified an older peak among paralogues on non-homologous chromosomes (*Ks* = 2.205). The YN00 peak at 0.0185 was unchanged across the three block filters.

After correction for lineage-specific substitution rates, orthologous divergence between *P. viridis* and *O. corymbosa* (*Ks* = 0.3389) and between *P. viridis* and *C. canephora* (*Ks* = 0.7003) substantially exceeded divergence among *P. viridis* homologues, indicating that the latter diverged well after the separation of these evolutionary lineages (Table S17B).

Bayesian molecular dating of 150 syntenic loci supported a relatively recent divergence of homologous gene copies. Across the 15 chromosome-set comparisons, posterior mean divergence times ranged from 2.02 to 5.52 Ma, differing by less than 0.30 Myr between alternative calibrations for each comparison. The posterior probability of divergence within the last 10 million years exceeded 97.8% in all 30 analyses of concatenated loci. All concatenated datasets met the convergence criteria, and overlapping 95% highest posterior density intervals provided little evidence for distinct periods of divergence among chromosome sets (Fig. 7C and Tables S3A–D).

### Syntenic depth, gene retention and directional asymmetry among homologues

To assess the conservation of gene content following polyploidisation, syntenic gene copy numbers in *P. viridis* were examined relative to diploid *C. canephora*. Of the 27,858 coffee genes analysed, 13,489 (48.42%) had at least one syntenic counterpart in *P. viridis*. Among these, 10,341 (76.66%) exhibited exact 1:6 correspondence, representing 76.66% of anchored coffee genes and 37.12% of all coffee genes analysed. This pattern indicates extensive preservation of gene copies at corresponding positions within conserved syntenic regions. (Fig. 8A and Table S18A).

**Figure 8.**
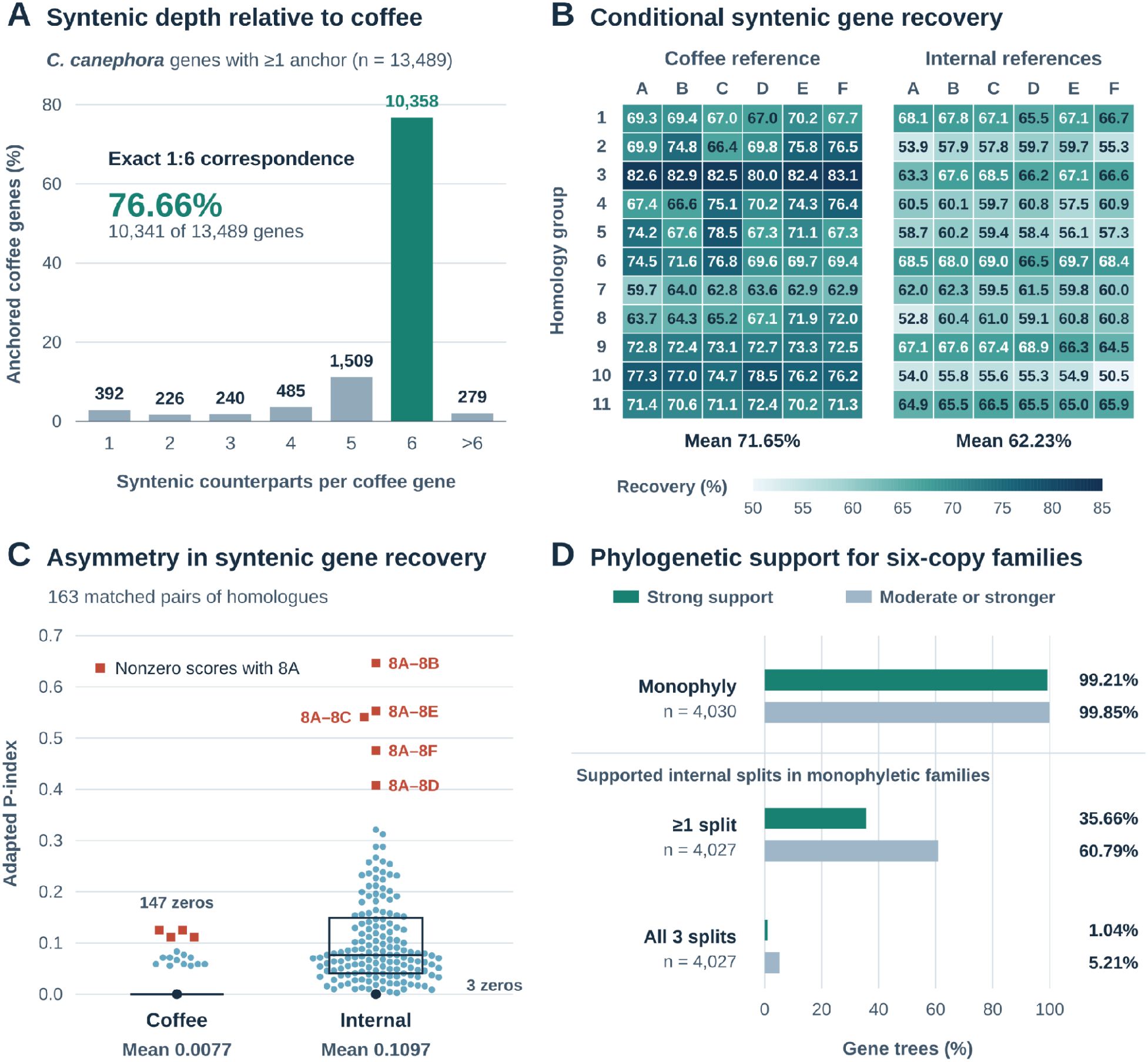
Syntenic gene recovery, directional asymmetry and phylogenetic relationships among homologues of *Psychotria viridis*. **(A)** Distribution of syntenic gene depth among 13,489 *Coffea canephora* genes with at least one syntenic counterpart in *P. viridis*. The bar at depth six includes all six-match genes. The highlighted percentage additionally requires one gene on each homologue of a single group. **(B)** Conditional syntenic gene recovery (%) across the 66 chromosomes using *C. canephora* as the external reference (left) or the other five homologues as internal references (right). Rows represent homology groups 1–11 and columns represent chromosome copies A–F. **(C)** Distribution of the adapted polyploidy index (P-index) across 163 homologous chromosome pairs evaluated using external and internal references. Boxes indicate interquartile ranges, and horizontal lines denote medians. Red squares highlight nonzero scores involving chromosome 8A. Zero-valued observations are summarised separately. **(D)** Phylogenetic support for the monophyly of the six *P. viridis* copies across 4,030 gene families and resolution of internal splits within 4,027 monophyletic families. Strong and moderate support required SH-aLRT/ultrafast bootstrap values ≥80%/95% and ≥70%/80%, respectively. Full resolution required support for all three internal splits of the unrooted six-copy subtree.

Mean conditional syntenic gene recovery across the 66 chromosomes was 71.65% relative to *C. canephora* and 62.23% when each chromosome was compared with its five homologues (Fig. 8B and Table S18B). Across 1,097 windows along coffee chromosomes with estimates for all six homologues, the median difference between the highest and lowest recovery was 2.0 percentage points (Fig. S7A(i)). With hapA as the reference, the median range across B–F was 12.7 percentage points in 2,053 windows with estimates for all five targets (Fig. S7A(ii)). The two profiles used different window units and sets of target chromosomes.

For the 163 of 165 homologue pairs with estimates under both reference designs, mean P-indices were 0.0077 and 0.1097 for external and internal references, respectively (Fig. 8C and Table S18C). With each of the four remaining homologues used in turn as the reference, 72.74% of the 12,963 window comparisons were neutral. Moreover, in 85 of the 165 pairs, the homologue exhibiting higher recovery changed with the reference chromosome, providing little evidence of widespread biased fractionation.

Chromosome 8A showed a consistent asymmetry. The five highest internal P-indices involved 8A (0.4078–0.6465), whereas comparisons among the remaining five homologues yielded values ≤0.0909. Syntenic gene recovery was consistently lower on 8A (52.79%) than on 8B–F (59.15–60.99%), despite its greater chromosome length and comparable number of annotated genes (Tables S4 and S18B,C).

Of the 316 window comparisons involving 8A, 178 showed lower recovery on 8A than on the other member of the pair, 132 were neutral and only six showed higher recovery on 8A (Fig. S7B). All five pairings of 8A with 8B–F yielded negative scores for 8A with each of the four remaining homologues as the reference. This asymmetry persisted across all 18 combinations of filtering criteria, window sizes and recovery thresholds, as well as after excluding each reference homologue in turn (Tables S18D,E).

However, when comparisons were restricted to reference gene positions evaluable across all six homologues, the range of recovery across the six group 8 homologues was 0.84, 0.80 and 1.70 percentage points using *C. canephora*, *O. pumila* and *C. roseus*, respectively (Table S18F). These results suggest that the asymmetry involving 8A may be concentrated in regions of variable synteny.

### Phylogenetic relationships and repetitive sequence differentiation

To investigate whether the six homologues retained evidence of distinct ancestral origins, phylogenetic relationships among gene copies and differences in repetitive DNA composition were examined.

The six *P. viridis* copies formed a clade distinct from the three reference species in 4,027 of 4,030 gene families. This grouping had strong support in 3,998 families (99.21% of all families). Of the 4,027 monophyletic families, 42 (1.04%) showed strong support for all three internal splits among the six copies. This number rose to 210 (5.21%) under the moderate support criteria (Fig. 8D and Tables S19A,B).

Alignments contained a median of nine informative nucleotide sites among the six copies. Families with zero, one, two or three strongly supported internal splits had medians of 7, 11, 17 and 28 informative sites, respectively (Table S19B).

Repetitive DNA composition also showed limited differentiation among homologues. SubPhaser assigned all six homologues to the same cluster in seven of the 11 homology groups, and 54 of the 66 chromosomes exhibited bootstrap support ≤50% for their cluster assignments (Fig. S8 and Table S19C). Although chromosome 8A clustered separately from the other five homologues, this assignment received low bootstrap support (35%).

Together, these analyses provided no consistent evidence that the six homologues could be partitioned into distinct ancestral subgenomes.

## Discussion

### Ancestral chromosome conservation and structural diversification

The chromosome-scale assembly of the Mairiporã accession independently confirms the hexaploid organisation of *Psychotria viridis* reported in the preprint by Qiu et al. (2026). Resolving all six homologues revealed that extensive structural variation at the DNA level can coexist with the conservation of ancestral chromosome architecture.

The 11 homology groups of *P. viridis* correspond almost one-to-one to the 11 chromosomes of *Ophiorrhiza pumila* (Fig. 6). Earlier comparisons of *O. pumila* and *Coffea canephora* documented extensive conservation of ancestral chromosome segments following the γ triplication shared by core eudicots (Denoeud et al., 2014, Rai et al., 2021). In *P. viridis*, ancestral assignments agreed for more than 99% of comparable syntenic gene pairs among homologues, whether assessed at individual genes or across 50-gene windows (Tables S15D–F).

Chromosome 2 of *C. canephora* illustrates how comparisons across Rubiaceae can help reconstruct this history. Rai et al. (2021) identified two regions of coffee chromosome 2 corresponding to chromosomes 2 and 9 of *O. pumila*. Fluorescence *in situ* hybridisation in *Coffea arabica* placed probes from these regions on separate chromosomes, raising the possibility of a misassembly in the earlier coffee reference. The same syntenic pattern persists in the Hi-C-scaffolded *C. canephora* DH200-94 v2.0 assembly (Salojärvi et al., 2024). In *P. viridis*, the two regions correspond predominantly to groups 1 and 11, respectively, across all six homologues (Fig. 6 and Tables S15H,I). Their separation in both *O. pumila* and *P. viridis* suggests that this arrangement predates hexaploidisation. Direct cytogenetic mapping in *C. canephora* could clarify whether the two regions are physically linked in coffee.

Long stretches of collinear genes remained recognisable across homologues despite inversions, translocations and duplications detected by whole-genome alignment (Figs. 1F and 5). An inversion, for example, can reverse a long segment while leaving neighbouring genes adjacent to one another. Structural rearrangements also affect approximately one fifth of the genome of the autotetraploid potato cultivar ‘Otava’ (H. Sun et al., 2022). In *P. viridis*, TEs covered 84.84% of unaligned reference DNA and 74.90% of syntenic reference DNA (Fig. S5A). High BUSCO and LAI scores support the representation of conserved genes and intact LTR retrotransposons (Ou et al., 2018), but the difficulty of aligning repeats limits estimates of how much unaligned DNA is unique to individual homologues.

The assembled nuclear genome was approximately 1.02 Gb smaller than the flow cytometry-based estimate of somatic DNA content. This discrepancy may reflect incomplete recovery of highly repetitive or nearly identical homologous sequences, uncertainties associated with cytometric measurements, or a combination of these factors. The high BUSCO and k-mer completeness estimates indicate extensive recovery of conserved genes and sequence diversity.

### Evolutionary origin and timing of hexaploidy

The older peak of synonymous divergence in *P. viridis*, also evident in the three reference genomes, is consistent with the retention of paralogues from the ancestral γ triplication shared by core eudicots (Jaillon et al., 2007). The observed differences in peak positions among species (Fig. 7A) may reflect lineage-specific variation in synonymous substitution rates and the progressive saturation of synonymous sites over evolutionary time (Vanneste et al., 2013).

The recent peak was associated predominantly with homologous chromosomes and was recovered by all three estimation methods (Fig. 7A,B and Table S17A). Its position in the YN00 analysis was unchanged across all three block filters (Table S17D). Divergence among homologues was substantially lower than the rate-corrected divergence of *P. viridis* from either *Oldenlandia corymbosa* or *C. canephora* (Table S17B).

For gene copies selected from this peak, posterior mean divergence times ranged from 2.02 to 5.52 Ma across comparisons and calibrations. The posterior probability of divergence within the past 10 million years exceeded 97.8% in all 30 analyses (Table S3A). The overlapping credible intervals provide little evidence for distinct periods of divergence among chromosome sets (Fig. 7C). Because ancestral genetic variation can predate genome multiplication, these estimates constrain the timing of gene divergence more directly than that of hexaploidisation (Doyle and Egan, 2010).

The six *P. viridis* copies formed a clade in nearly all gene families, yet only 1.04% of these families resolved all three internal splits with strong support (Fig. 8D). Families with fewer supported splits also had fewer informative sites (Table S19B), suggesting that limited sequence divergence made it difficult to identify which homologues were most closely related.

SubPhaser (Jia et al., 2022) grouped all six homologues together in seven of the 11 homology groups. Bootstrap support was ≤50% for 54 of the 66 chromosome assignments (Fig. S8 and Table S19C). Repetitive DNA composition thus provided little evidence for a consistent partition into parental subgenomes.

The limited phylogenetic resolution among homologous copies and the low bootstrap support for most chromosome assignments constrain our ability to discriminate among alternative polyploidisation scenarios. Monophyly of the six copies relative to representatives of other genera would also be compatible with hybridisation among closely related Psychotria lineages as hybridisation between closely related progenitors could produce similar patterns (Session, 2024). Broader sampling within *Psychotria* could help identify potential progenitors, while segregation analyses could test for preferential pairing among homologues (Lv et al., 2024).

### Gene retention and early differentiation among homologues

Fractionation is the progressive loss of duplicated gene copies following genome duplication. When one chromosome complement consistently loses more copies than another, biased fractionation can contribute to long-term subgenome differentiation (Garsmeur et al., 2014, Wang et al., 2019).

Of the *C. canephora* genes with detectable syntenic counterparts in *P. viridis*, 76.66% had exactly one counterpart on each of the six homologues (Fig. 8A). This correspondence indicates extensive preservation of gene content and position within the regions accessible to this comparison. The adapted P-index addressed whether particular homologues consistently yielded more syntenic counterparts across genomic regions.

Recovery varied along chromosomes with both coffee and hapA as references (Fig. S7A). Most non-overlapping windows in the internal P-index analysis were neutral, and in 85 of 165 pairs the homologue with higher recovery changed with the choice of reference (Fig. 8C and Table S18C). These patterns provide little evidence of widespread biased fractionation. Similar losses across homologues could also produce balanced recovery, and a missing syntenic match may reflect gene relocation, sequence divergence or incomplete annotation. The overall extent of fractionation therefore remains uncertain.

Chromosome 8A was a consistent exception. The internal P-index ranged from 0.4078 to 0.6465 for pairs involving 8A but never exceeded 0.0909 for pairs among 8B–F (Table S18C). Recovery on 8A was lower than on each of its five homologues across all 18 parameter combinations and when each reference was omitted in turn (Fig. S7B and Tables S18D,E). Yet 8A was the longest homologue in its group and its gene count fell within the range for 8B–F (Table S4).

In exploratory comparisons with *C. canephora*, *O. pumila* and *Catharanthus roseus*, recovery differed little among the six homologues when restricted to positions evaluable in all six (Table S18F). This restriction favours conserved regions, but the contrast suggests that the asymmetry involving 8A may be concentrated in regions of variable synteny. The separate clustering of 8A by SubPhaser received only 35% bootstrap support (Fig. S8C), providing little basis for attributing this asymmetry to a distinct parental origin.

### Transposable elements and chromosome evolution

Among intact elements with positive age estimates, median insertion ages of *Gypsy* (1.02 Ma) and *Copia* (1.23 Ma) were lower than the posterior mean divergence times of the selected gene copies (Figs. 2B,C and 7C). This pattern suggests substantial recent retrotransposon activity. However, older insertions are less likely to survive intact, and gene conversion can reduce divergence between paired LTRs (Ma et al., 2004, Jedlicka et al., 2020). Uncertainty in the substitution rate for *P. viridis* further limits temporal comparisons. Whether retrotransposon proliferation and individual rearrangements preceded or followed hexaploidisation remains to be determined.

Athila, Tekay and CRM together account for approximately one fifth of the *P. viridis* assembly, yet their chromosomal distributions differ markedly. CRM showed the strongest positional conservation among homologues. Intact CRM elements and other CRM-derived sequences reached peak coverage in overlapping regions on 64 of the 66 chromosomes (Figs. 3 and S3A), suggesting that particular regions favour CRM accumulation or persistence. The corresponding peaks overlapped on 16 chromosomes for Tekay and only two for Athila (Table S11A).

Qiu et al. (2026) reported enrichment of CRM retrotransposons in CENH3-associated chromatin in another *P. viridis* accession. The conserved positions of CRM peaks in the Mairiporã accession are consistent with a centromeric or pericentromeric distribution. Direct mapping of CENH3 occupancy in the Mairiporã accession would test whether the CRM peaks coincide with functional centromeres or lie in the surrounding regions.

Tekay showed a distinct association with structural variation. In all five chromosome-set comparisons, Tekay coverage was higher near translocation and duplication boundaries than in neighbouring control regions. Across all TE lineages combined, enrichment at these boundaries depended on rearrangement size. Coverage was higher than at nearby positions on the same chromosome when all sizes were pooled, but lower for translocations and duplications spanning ≥100 kb. The latter result warrants caution for duplications because few met this threshold (Table S14D). Inversions contained abundant repetitive DNA, yet overall TE coverage was lower at their boundaries than in neighbouring regions (Fig. S5B). Thus, high TE coverage within a rearranged region does not necessarily predict enrichment at its boundaries.

Recombination between dispersed TE copies can generate structural rearrangements in plants (Vicient and Casacuberta, 2017). The recurrent enrichment of Tekay near translocation and duplication boundaries identifies this lineage as a candidate contributor to chromosome restructuring. Testing this hypothesis would require examining individual junctions for evidence of recombination between homologous Tekay copies.

### Conservation of the methylation landscape among homologues

Across all 66 chromosomes, leaf CpG methylation increased with TE coverage and decreased with gene density (Fig. 4). The high methylation of TEs and low methylation of untranslated regions are consistent with patterns observed across angiosperms and with the role of DNA methylation in TE silencing (Niederhuth et al., 2016, Zhang et al., 2018). Although TE-rich regions generally contained fewer genes, TE coverage remained the stronger correlate of methylation after accounting for the overlap between these associations and variation in CpG sampling.

Homologues resembled one another in both mean methylation and the positions of highly and weakly methylated regions. In ten of the 11 groups, regions with higher or lower methylation than predicted from TE coverage, gene density, sequencing depth and CpG counts still tended to occupy similar relative positions on homologues. In group 2, adjusted profiles were no more similar among homologues than between chromosome groups (Table S12E). The regional distribution of genes and TEs therefore explains only part of this similarity.

In hexaploid wheat, many genic sites share methylation states across the three subgenomes, alongside differences affecting individual genes (Gardiner et al., 2015). Wheat also retains similar TE family proportions and gene spacing across subgenomes despite extensive turnover of individual TE insertions (Wicker et al., 2018). In *P. viridis*, recent shared ancestry and conserved chromosome architecture may likewise contribute to the similarity of regional methylation profiles.

The analysis compared regional averages at equivalent relative positions along chromosomes in leaves from a single accession. Individual CpG sites were not aligned across homologues. Whether individual CpG sites share methylation states across homologues, tissues and accessions remains an open question.

### Implications for the evolution of specialised metabolism

The widespread retention of syntenic gene copies provides a baseline for studying specialised metabolism in *P. viridis*. The recent characterisation of enzymes involved in *N,N*-dimethyltryptamine (DMT) biosynthesis, including the methyltransferase PvNMT1, identifies specific genes for testing whether this pattern extends to specialised metabolism (Berman et al., 2026, Qiu et al., 2026).

The assembly makes it possible to test whether genes in this pathway retain one copy at corresponding positions on all six homologues. Conserved flanking genes could help distinguish local duplication or loss from differences in annotation. Even where copy number is conserved, comparisons of expression and DNA methylation across homologues and tissues could reveal regulatory divergence.

## Conclusions

The combined evidence from molecular dating, gene phylogenies and repetitive DNA composition is consistent with a relatively recent autopolyploid origin of *Psychotria viridis*. Despite extensive structural variation, the six homologues retain a highly conserved ancestral chromosome architecture, show largely balanced syntenic gene recovery and share regional patterns of leaf CpG methylation. Chromosome 8A illustrates how a single homologue can differ consistently in gene recovery within this conserved architecture.

The conserved chromosomal distribution of CRM retrotransposons and the recurrent association of Tekay with translocation and duplication boundaries link these two retrotransposon lineages to different features of chromosome organisation.

The chromosome-scale genome assembly, transcript annotation and leaf methylation profiles of this clonally maintained accession from Mairiporã (voucher JABU3390) provide a reference for testing how widely these patterns are shared across *P. viridis* populations. These resources position *P. viridis* as an emerging model for studying how polyploidisation shapes chromosome organisation, gene regulation and specialised metabolism in plants.

## Acknowledgements

The authors thank the Centro Espírita Beneficente União do Vegetal, particularly the members of Núcleo Menino Galante in Mairiporã, for access to cultivated *Psychotria viridis* and support during collection. José Beethoven Figueiredo Barbosa assisted with sample collection.

## Author contributions

V.T., S.S.S.L., F.P. and A.M.V. conceived the study. S.S.S.L., S.R.S and A.M.V. collected the samples. V.T., J.P.C.F., S.R.S. and A.M.V. curated the data. V.T., J.P.C.F., A.P.M., S.R.S. and A.M.V. performed the formal analyses. A.P.M., S.R.S. and V.F.O.M. conducted the investigation. V.T., A.P.M. and A.M.V. developed the methodology. V.T. and A.M.V. developed the software. V.F.O.M., F.P. and A.M.V. provided resources and acquired funding. F.P. and A.M.V. administered and supervised the project. V.T., A.P.M. and A.M.V. prepared the visualisations. V.T. and A.M.V. wrote the original draft. All authors reviewed and edited the manuscript.

## Data availability

The sequencing project is registered under NCBI BioProject PRJNA819420 and BioSample SAMN26930853. The reported sequence accessions are SRR41237819 (HiFi), SRR41237818 (Omni-C), SRR41302643 (Iso-Seq) and SRR41456096 (HiFi with methylation calls). Chromosome sets A–F are registered under PRJNA1542660, PRJNA1542659, PRJNA1542658, PRJNA1542657, PRJNA1542656 and PRJNA1542655, respectively. The genome assembly and annotations are available through AyahuascaDB (https://plantgenomics.ncc.unesp.br/Genomes/AyahuascaDB/resources/). The associated dataset has also been deposited in Zenodo (https://doi.org/10.5281/zenodo.23440814).

## Access to genetic heritage

Access to Brazilian genetic heritage was registered with SisGen under registration A3D39A2.

## Use of generative AI

ChatGPT (OpenAI) assisted with English-language editing and code development. The authors are responsible for the final text.

## Supplementary material

Supplementary Tables S1–S19 and Figures S1–S8 accompany this article. The supplementary document and workbook include a guide to the tables.

