## Supplemental Material for "A chromosome-scale reference genome for hexaploid *Psychotria viridis* provides insights into gene retention and DNA methylation during early polyploid evolution"

Vitor Trinca et al.

#### Supplementary table guide

Tables S1, S2, S8, S11 and S12 are presented below. The companion workbook contains the data for Tables S1, S3–S10 and S12–S19, including all 88,467 positive-age records in Table S1B.

| Table | Content and interpretation |
| --- | --- |
| S1A,B | Insertion ages of intact *Copia* and *Gypsy* elements and individual records for Fig. 2B,C. |
| S2A,B | Comparative genome references and flow cytometry of the Mairiporã accession. |
| S3A–D | Dating under two calibrations, prior-only analyses, 150 loci and convergence diagnostics. |
| S4 | Chromosome lengths and gene counts before and after filtering for collinearity. |
| S5 | Omni-C mapping statistics per set. Per-set counts should not be summed. |
| S6 | Assembly and protein BUSCO scores for the 2,026 embryophyta_odb12 groups. |
| S7A,B | Assembly statistics, LTR Assembly Index, Inspector and Merqury. |
| S8A–C | Gene and transcript statistics and sensitivity of gene spans to the five excluded models. |
| S9 | TE classes, counts and masked lengths. The hierarchy includes subtotals and should not be summed across levels. |
| S10 | Terminal TE categories and lineage assignments, including those omitted from Fig. 2A. |
| S11A–C | Peak positions of Tekay, Athila and CRM across homology groups. |
| S12A–E | Leaf CpG methylation by chromosome and genomic feature, excluded models, sensitivity analyses, regional correlations and profile similarity. |
| S13A–C | Collinear gene pairs within and between sets and reciprocal chromosome matches. |
| S14A–E | SyRI summaries and TE coverage of structural variants and their boundaries. |
| S15A–C | Ancestral assignments by species, chromosome and physical interval. |
| S15D–I | Ancestral concordance, filter sensitivity and interspecific chromosome matches. |
| S16A,B | NG86 Gaussian fits, plotted amplitudes and retained blocks by interval and comparison. |
| S17A–D | NG86, CODEML and YN00 estimates, rate corrections and Gaussian mixture models. |
| S18A–F | Syntenic depth, recovery, P-index, reference sensitivity and group 8 comparisons. |
| S19A–C | Monophyly, internal splits, informative nucleotide sites and SubPhaser assignments. |

##### Supplementary figures

S1 Omni-C maps  S2 Chromosome maps  S3 *Gypsy* peak positions  S4A–C Leaf CpG profiles
S5 TEs and structural variants  S6 $K_s$ mixture model  S7 Syntenic gene recovery  S8 SubPhaser

#### Table S1A. Insertion ages of intact LTR retrotransposons

Counts refer to intact elements assigned to Copia or Gypsy in Chacrona.pass.list. The A–F row pools all six chromosome sets. Age statistics (Ma) include only positive estimates.

##### Copia

| Set | Total | Age = 0 | Age > 0 | Mean | SD | Median | Q1 | Q3 |
|---|---|---|---|---|---|---|---|---|
| A–F | 34,750 | 1,928 | **32,822** | 1.35 | 0.92 | 1.23 | 0.62 | 1.88 |
| A | 6,255 | 349 | **5,906** | 1.35 | 0.92 | 1.22 | 0.62 | 1.87 |
| B | 5,803 | 326 | **5,477** | 1.34 | 0.92 | 1.22 | 0.60 | 1.88 |
| C | 5,871 | 335 | **5,536** | 1.36 | 0.93 | 1.23 | 0.62 | 1.90 |
| D | 5,548 | 293 | **5,255** | 1.34 | 0.93 | 1.22 | 0.60 | 1.87 |
| E | 5,708 | 302 | **5,406** | 1.37 | 0.94 | 1.25 | 0.64 | 1.89 |
| F | 5,565 | 323 | **5,242** | 1.34 | 0.90 | 1.23 | 0.61 | 1.85 |

##### Gypsy

| Set | Total | Age = 0 | Age > 0 | Mean | SD | Median | Q1 | Q3 |
|---|---|---|---|---|---|---|---|---|
| A–F | 56,565 | 920 | **55,645** | 1.25 | 0.99 | 1.02 | 0.47 | 1.79 |
| A | 9,617 | 167 | **9,450** | 1.27 | 1.01 | 1.04 | 0.49 | 1.82 |
| B | 9,640 | 158 | **9,482** | 1.26 | 1.00 | 1.02 | 0.47 | 1.80 |
| C | 9,640 | 163 | **9,477** | 1.22 | 0.98 | 1.00 | 0.45 | 1.75 |
| D | 9,423 | 159 | **9,264** | 1.24 | 0.99 | 1.01 | 0.46 | 1.78 |
| E | 9,255 | 132 | **9,123** | 1.24 | 0.99 | 1.01 | 0.47 | 1.79 |
| F | 8,990 | 141 | **8,849** | 1.25 | 0.98 | 1.02 | 0.48 | 1.80 |

SD denotes the sample standard deviation. Q1 and Q3 are the 25th and 75th percentiles. Reported ages agree with Jukes–Cantor correction (Jukes and Cantor, 1969) and a substitution rate of $1.2 \times 10^{-8}$ per site per year, within the precision of the recorded LTR identities. This rate has no independent calibration in *P. viridis*.

#### Table S1B. Individual records underlying Fig. 2B,C

The workbook lists 88,467 positive-age elements. It gives the set, chromosome, one-based inclusive coordinates, strand, original classification, superfamily, paired LTR identity, age in years and Ma, and source line. The lower coordinate is shown first on both strands. A question mark denotes an undetermined strand.

The 2,848 records with zero estimated age are counted in Table S1A. All positive estimates contribute to the means, medians and density normalisation. The first displayed bin begins at 0.05 Ma. The 169 *Copia* and 1,633 *Gypsy* estimates below that boundary are included in Table S1B.

### Table S2. Comparative references and nuclear DNA content

#### A Reference assemblies and annotations

| Reference | Assembly or annotation | Use |
| --- | --- | --- |
| *Coffea canephora* | DH200-94 v2.0<br>Coffee Genome Hub | Chromosome comparisons, gene recovery and phylogenies. See the note below for dating. |
| *Oldenlandia corymbosa* | Ocorymbosa-M15.v1<br>GCA_949775105.1 | Divergence, relative rates and dating |
| *Vitis vinifera* | Phytozome v13, annotation v2.1 | Divergence, relative rates and dating |
| *Ophiorrhiza pumila* | Opu_r1.4, GCA_016586305.1<br>Kazusa Genome Database | Ancestral projection, four-species comparisons and gene trees |
| *Catharanthus roseus* | Pacifica XP Burgundy, Figshare<br>10.6084/m9.figshare.21300513.v1 | Ancestral projection, four-species comparisons and gene-tree rooting |

Only chromosome-associated coding sequences and proteins were retained. The DH200-94 v2.0 reference applies to the synteny analyses. The divergence and dating analyses also used *C. canephora*. Table S3C preserves the original rna-GSCOC_T identifiers for the dating loci. References are given in the main text.

#### B Flow cytometry of the Mairiporã accession

| Quantity | Value | Basis |
| --- | --- | --- |
| Individuals | 4 | One clonal population |
| Technical measurements | 14 | Two individuals in triplicate and two in quadruplicate |
| Somatic DNA content (2C) | 9.93 pg | Reported estimate |
| DNA equivalent of 2C | 9.712 Gb | 9.93 pg × 978 Mb per pg |
| DNA equivalent of 1C | 4.856 Gb | Half the estimated 2C value |
| Assembly relative to 2C | 89.54% | 8,695,356,615 bp / 9,711,540,000 bp |

Technical measurements are nested within individuals. The assembly targets the somatic complement of six homologues in each of 11 groups.

### Table S8A. High-confidence annotation across the six chromosome sets

#### Gene models and coding sequences, including alternative isoforms

| Metric | All | A | B | C | D | E | F |
|---|---|---|---|---|---|---|---|
| Gene models | **249,227** | 42,866 | 42,529 | 42,037 | 41,883 | 41,089 | 38,823 |
| CDSs | **311,897** | 53,554 | 53,194 | 52,585 | 51,929 | 51,648 | 48,987 |
| Complete CDSs | **310,260** | 53,263 | 52,919 | 52,304 | 51,690 | 51,361 | 48,723 |
| Start only | **602** | 112 | 99 | 108 | 95 | 84 | 104 |
| Stop only | **717** | 123 | 116 | 112 | 106 | 149 | 111 |
| Neither codon | **318** | 56 | 60 | 61 | 38 | 54 | 49 |
| Mean gene span (bp) | **4,753** | 4,042 | 7,486 | 6,376 | 3,443 | 3,475 | 3,551 |
| Mean CDS length (bp) | **1,122** | 1,124 | 1,119 | 1,121 | 1,108 | 1,129 | 1,133 |
| Exons per transcript | **4.92** | 4.89 | 4.92 | 4.90 | 4.88 | 4.95 | 5.00 |
| Introns per transcript | **3.92** | 3.89 | 3.92 | 3.90 | 3.88 | 3.95 | 4.00 |

The annotation includes all models. Each gene contributes one genomic span. Counts of coding sequences (CDSs) include alternative isoforms. A complete CDS has both a start and a stop codon.

#### Protein BUSCO scores (%)

| Protein dataset and category | All | A | B | C | D | E | F |
|---|---|---|---|---|---|---|---|
| All isoforms, complete | **99.6** | 98.1 | 97.7 | 97.9 | 95.0 | 97.1 | 95.8 |
| Primary, complete | **99.5** | 98.0 | 97.6 | 97.7 | 94.8 | 96.8 | 95.5 |
| Primary, single copy | **0.3** | 90.1 | 92.1 | 92.5 | 90.2 | 92.8 | 90.7 |
| Primary, duplicated | **99.2** | 7.8 | 5.6 | 5.2 | 4.6 | 4.0 | 4.8 |
| Primary, fragmented | **0.2** | 1.0 | 0.9 | 0.9 | 1.2 | 1.5 | 1.5 |
| Primary, missing | **0.2** | 1.0 | 1.4 | 1.4 | 4.0 | 1.7 | 3.0 |

BUSCO scores refer to embryophyta_odb12. Single-copy and duplicated groups together comprise the complete category. Percentages are rounded independently.

#### Scope of the annotation and methylation analyses

All 249,227 gene models contributed to the annotation inventory. Five models with uncertain spatial boundaries were excluded from gene-density and gene-associated methylation analyses. Tables S8C and S12C identify the affected sets and models. All valid CpG calls remained available for chromosome-wide estimates.

#### Table S8B. Primary transcript annotation

| Metric | All | A | B | C | D | E | F |
|---|---|---|---|---|---|---|---|
| Genes | **249,227** | 42,866 | 42,529 | 42,037 | 41,883 | 41,089 | 38,823 |
| Transcripts | **249,227** | 42,866 | 42,529 | 42,037 | 41,883 | 41,089 | 38,823 |
| Exons | **1,028,607** | 176,083 | 175,357 | 172,892 | 171,601 | 169,835 | 162,839 |
| Introns | **779,380** | 133,217 | 132,828 | 130,855 | 129,718 | 128,746 | 124,016 |
| CDSs | **249,227** | 42,866 | 42,529 | 42,037 | 41,883 | 41,089 | 38,823 |
| Complete CDSs | **247,597** | 42,575 | 42,257 | 41,759 | 41,644 | 40,802 | 38,560 |
| Start only | **600** | 112 | 99 | 106 | 95 | 84 | 104 |
| Stop only | **716** | 123 | 116 | 112 | 106 | 149 | 110 |
| Neither codon | **314** | 56 | 57 | 60 | 38 | 54 | 49 |
| Overlapping genes | **18,922** | 3,215 | 5,279 | 3,436 | 2,371 | 2,453 | 2,168 |
| Contained genes | **10,274** | 1,753 | 3,832 | 1,989 | 968 | 961 | 771 |
| Longest gene (bp) | **131,186,369** | 24,281,452 | 131,186,369 | 80,678,954 | 272,975 | 267,115 | 186,635 |
| Longest mRNA (bp) | **39,437,135** | 24,281,452 | 39,437,135 | 282,272 | 266,612 | 266,922 | 186,635 |
| Longest intron (bp) | **39,433,759** | 24,273,977 | 39,433,759 | 191,861 | 166,069 | 149,769 | 185,502 |

One representative transcript was retained per gene. Gene records can span several transcript models in the complete annotation. The longest gene, transcript and intron in a set may therefore come from different records. All five unusual gene models remain in this inventory.

#### Table S8C. Influence of the five models on gene span

| Set | All genes | Retained | Mean, all (bp) | Mean, retained (bp) | Median, all (bp) | Median, retained (bp) |
|---|---|---|---|---|---|---|
| A | 42,866 | 42,865 | 4,042 | **3,476** | 1,723 | 1,723 |
| B | 42,529 | 42,527 | 7,486 | **3,474** | 1,718 | 1,717 |
| C | 42,037 | 42,035 | 6,376 | **3,460** | 1,734 | 1,734 |
| D | 41,883 | 41,883 | 3,443 | **3,443** | 1,710 | 1,710 |
| E | 41,089 | 41,089 | 3,475 | **3,475** | 1,743 | 1,743 |
| F | 38,823 | 38,823 | 3,551 | **3,551** | 1,783 | 1,783 |
| Total | 249,227 | 249,222 | 4,753 | **3,479** | 1,735 | 1,734 |

Retained models form the input to the gene-associated methylation analysis, before applying the minimum of five observed CpGs per gene compartment. Genomic spans use both endpoints of each gene record. Pooled means and medians were calculated across genes.

The five excluded records span 24.28–131.19 Mb. The longest retained record spans 313,647 bp. Table S12C gives the coordinates and structural evidence for each exclusion.

### Table S11. Chromosomal distribution of Tekay, Athila and CRM

#### A Overlap between peaks of intact elements and remaining sequences

| Lineage | Chromosomes | Overlapping | Identical | Disjoint |
| --- | --- | --- | --- | --- |
| Tekay | 66 | 16 | 2 | 50 |
| Athila | 66 | 2 | 0 | 64 |
| CRM | 66 | 64 | 38 | 2 |

For each chromosome, the 5-Mb window with the highest coverage of intact elements was compared with the peak window for the remaining bases of the same lineage. Overlapping windows include identical windows. Counts refer to chromosomes (Fig. S3A).

#### B Differences in peak position between chromosomes

| Lineage | Homologues | Different groups | Contrast | Adjusted P |
| --- | --- | --- | --- | --- |
| Tekay | 9.27 | 14.01 | 4.74 | 0.00003 |
| Athila | 14.31 | 19.59 | 5.28 | 0.00003 |
| CRM | 3.29 | 14.44 | 11.14 | 0.00003 |

Positions are the midpoints of 5-Mb peak windows for all annotations of each lineage, expressed as percentages of chromosome length (Fig. S3B). Entries are mean absolute differences for 165 homologous pairs and 1,650 pairs from different groups. Each pair spans two chromosome sets.

Contrasts subtract the mean for homologues from the mean for different groups. All differences are in percentage points and were calculated before rounding. Two-sided permutation P values were calculated as $(k + 1)/100,000$, where $k$ is the number of absolute contrasts at least as large as observed in 99,999 permutations. For each lineage, $k$ was zero. The three P values were adjusted by the Bonferroni method.

#### C Sensitivity to window size and chromosome orientation

| Window | Lineage | Homologues | Different groups | Contrast |
| --- | --- | --- | --- | --- |
| 3 Mb | Tekay | 10.67 | 15.04 | 4.37 |
| 3 Mb | Athila | 16.05 | 21.55 | 5.50 |
| 3 Mb | CRM | 3.62 | 14.76 | 11.14 |
| 10 Mb | Tekay | 9.41 | 13.58 | 4.17 |
| 10 Mb | Athila | 11.14 | 18.38 | 7.24 |
| 10 Mb | CRM | 3.48 | 14.58 | 11.10 |
| 5 Mb, nearer end | Tekay | 6.26 | 7.64 | 1.38 |
| 5 Mb, nearer end | Athila | 7.82 | 11.32 | 3.50 |
| 5 Mb, nearer end | CRM | 2.63 | 7.59 | 4.96 |

The 3- and 10-Mb windows were scanned in 1-Mb steps. The final three rows use the distance from each 5-Mb peak centre to the nearer chromosome end, expressed as a percentage of chromosome length. This measure is unchanged if a chromosome is reversed. All comparisons in C are descriptive.

### Table S12A. Leaf CpG methylation by chromosome

#### Homology groups 1–6

| Chr. | Reference CpGs | Observed CpGs | Ratio (%) | Depth (×) | Site (%) | Depth wt. (%) | Capped (%) | Sites ≥80% (%) |
|---|---|---|---|---|---|---|---|---|
| 1A | 3,096,063 | 1,055,644 | 34.10 | 4.99 | 85.08 | 84.96 | 84.96 | 83.41 |
| 1B | 3,053,427 | 994,035 | 32.55 | 4.92 | 84.87 | 84.71 | 84.77 | 83.19 |
| 1C | 3,042,236 | 1,002,445 | 32.95 | 4.98 | 84.80 | 83.74 | 84.75 | 83.06 |
| 1D | 2,982,925 | 1,181,877 | 39.62 | 5.05 | 85.28 | 85.10 | 85.27 | 83.54 |
| 1E | 2,940,786 | 999,400 | 33.98 | 4.94 | 84.70 | 84.52 | 84.57 | 82.98 |
| 1F | 2,918,816 | 1,189,607 | 40.76 | 5.12 | 84.56 | 84.23 | 84.57 | 82.83 |
| 2A | 2,814,729 | 1,039,907 | 36.95 | 5.06 | 86.33 | 86.12 | 86.24 | 84.78 |
| 2B | 2,699,794 | 886,866 | 32.85 | 5.07 | 86.06 | 83.67 | 85.89 | 84.52 |
| 2C | 2,636,355 | 1,010,354 | 38.32 | 5.09 | 85.38 | 85.25 | 85.30 | 83.75 |
| 2D | 2,621,071 | 873,959 | 33.34 | 4.99 | 85.10 | 84.69 | 84.80 | 83.51 |
| 2E | 2,555,604 | 977,593 | 38.25 | 5.04 | 85.64 | 85.48 | 85.56 | 84.14 |
| 2F | 2,530,544 | 799,640 | 31.60 | 4.96 | 84.53 | 83.72 | 84.21 | 82.68 |
| 3A | 2,862,304 | 1,053,693 | 36.81 | 4.98 | 85.68 | 85.66 | 85.65 | 84.08 |
| 3B | 2,797,556 | 1,047,146 | 37.43 | 5.04 | 85.05 | 84.14 | 84.90 | 83.61 |
| 3C | 2,794,804 | 1,041,546 | 37.27 | 5.01 | 85.61 | 85.42 | 85.55 | 84.30 |
| 3D | 2,784,975 | 864,300 | 31.03 | 4.86 | 85.17 | 85.06 | 85.07 | 83.67 |
| 3E | 2,735,660 | 1,015,898 | 37.14 | 4.98 | 85.40 | 85.29 | 85.35 | 83.99 |
| 3F | 2,750,013 | 1,033,977 | 37.60 | 6.34 | 85.10 | 67.61 | 84.75 | 83.67 |
| 4A | 2,029,538 | 758,056 | 37.35 | 5.06 | 84.75 | 84.62 | 84.87 | 83.05 |
| 4B | 1,930,272 | 760,793 | 39.41 | 5.20 | 84.20 | 81.00 | 84.07 | 82.38 |
| 4C | 1,918,846 | 747,034 | 38.93 | 5.03 | 84.03 | 83.91 | 83.91 | 82.17 |
| 4D | 1,903,272 | 538,221 | 28.28 | 6.04 | 82.95 | 67.83 | 82.14 | 81.03 |
| 4E | 1,881,355 | 635,744 | 33.79 | 4.97 | 83.12 | 82.06 | 83.04 | 80.92 |
| 4F | 1,891,948 | 556,717 | 29.43 | 4.94 | 83.18 | 82.55 | 82.91 | 81.11 |
| 5A | 1,956,501 | 601,772 | 30.76 | 4.97 | 83.14 | 82.38 | 83.09 | 81.16 |
| 5B | 1,880,506 | 611,103 | 32.50 | 4.95 | 82.88 | 82.31 | 82.78 | 80.89 |
| 5C | 1,839,752 | 709,761 | 38.58 | 5.12 | 83.08 | 81.84 | 82.96 | 81.08 |
| 5D | 1,829,436 | 643,145 | 35.16 | 5.03 | 84.42 | 84.42 | 84.42 | 82.38 |
| 5E | 1,815,073 | 713,078 | 39.29 | 5.43 | 82.97 | 77.60 | 82.68 | 80.77 |
| 5F | 1,736,743 | 526,601 | 30.32 | 5.10 | 82.80 | 79.81 | 82.57 | 80.85 |
| 6A | 1,898,356 | 625,042 | 32.93 | 4.94 | 81.28 | 80.97 | 80.96 | 79.26 |
| 6B | 1,860,542 | 626,640 | 33.68 | 5.32 | 81.47 | 81.82 | 81.35 | 79.37 |
| 6C | 1,815,869 | 673,226 | 37.07 | 5.06 | 81.50 | 81.49 | 81.49 | 79.44 |
| 6D | 1,783,306 | 689,826 | 38.68 | 6.58 | 82.34 | 84.46 | 82.50 | 80.53 |
| 6E | 1,747,498 | 565,225 | 32.34 | 7.27 | 80.78 | 83.18 | 80.72 | 78.65 |
| 6F | 1,726,473 | 607,833 | 35.21 | 5.10 | 81.19 | 79.76 | 81.03 | 79.06 |

The ratio is the number of observed CpGs divided by the reference count. Mean depth is reported per observed site. Site means assign equal weight to each call. Depth weighting uses all observations or caps the weight at ten per site. The final column gives the percentage of observed sites with methylation ≥80%.

All 56,790,768 calls on the 66 chromosomes were retained. The genome-wide mean was 83.88%.

#### Table S12A. Leaf CpG methylation by chromosome (continued)

##### Homology groups 7–11

| Chr. | Reference CpGs | Observed CpGs | Ratio (%) | Depth (×) | Site (%) | Depth wt. (%) | Capped (%) | Sites ≥80% (%) |
|---|---|---|---|---|---|---|---|---|
| 7A | 2,127,888 | 753,887 | 35.43 | 5.06 | 83.28 | 82.99 | 83.05 | 80.94 |
| 7B | 2,027,108 | 809,333 | 39.93 | 5.09 | 83.46 | 83.08 | 83.24 | 81.34 |
| 7C | 1,999,271 | 770,515 | 38.54 | 5.15 | 83.19 | 82.58 | 83.09 | 81.02 |
| 7D | 1,986,607 | 725,725 | 36.53 | 5.23 | 83.36 | 80.66 | 83.15 | 81.30 |
| 7E | 1,965,024 | 668,079 | 34.00 | 5.29 | 82.43 | 78.10 | 82.08 | 80.24 |
| 7F | 1,880,432 | 599,965 | 31.91 | 4.95 | 83.24 | 82.94 | 83.16 | 81.19 |
| 8A | 2,573,384 | 813,639 | 31.62 | 4.97 | 84.27 | 83.20 | 83.91 | 82.26 |
| 8B | 2,733,201 | 954,858 | 34.94 | 5.12 | 85.11 | 84.82 | 85.00 | 83.01 |
| 8C | 2,605,101 | 972,416 | 37.33 | 5.24 | 84.92 | 85.00 | 85.05 | 82.84 |
| 8D | 2,598,529 | 939,760 | 36.17 | 5.02 | 86.64 | 86.57 | 86.65 | 84.91 |
| 8E | 2,580,761 | 1,103,403 | 42.75 | 5.29 | 85.34 | 84.34 | 85.23 | 83.45 |
| 8F | 2,347,815 | 718,341 | 30.60 | 5.09 | 83.95 | 83.14 | 83.82 | 81.76 |
| 9A | 2,872,745 | 1,005,466 | 35.00 | 5.01 | 82.46 | 82.08 | 82.23 | 80.51 |
| 9B | 2,766,937 | 839,664 | 30.35 | 4.85 | 82.90 | 82.73 | 82.75 | 80.81 |
| 9C | 2,764,774 | 844,528 | 30.55 | 5.08 | 82.13 | 80.09 | 81.84 | 79.98 |
| 9D | 2,698,070 | 1,044,851 | 38.73 | 5.14 | 82.43 | 80.84 | 82.08 | 80.47 |
| 9E | 2,647,121 | 1,037,633 | 39.20 | 5.16 | 82.72 | 80.78 | 82.57 | 80.56 |
| 9F | 2,695,069 | 914,623 | 33.94 | 5.09 | 82.67 | 82.85 | 82.81 | 80.36 |
| 10A | 2,866,834 | 933,953 | 32.58 | 5.09 | 83.78 | 82.97 | 83.74 | 81.68 |
| 10B | 2,855,544 | 588,768 | 20.62 | 5.10 | 80.47 | 79.97 | 80.48 | 77.91 |
| 10C | 2,803,332 | 580,043 | 20.69 | 5.27 | 81.28 | 81.89 | 81.74 | 79.06 |
| 10D | 2,729,405 | 1,110,073 | 40.67 | 5.14 | 83.69 | 83.60 | 83.64 | 81.58 |
| 10E | 2,659,335 | 853,447 | 32.09 | 5.11 | 82.62 | 80.52 | 82.38 | 80.38 |
| 10F | 2,597,204 | 982,634 | 37.83 | 5.09 | 83.62 | 83.27 | 83.49 | 81.43 |
| 11A | 3,194,718 | 1,081,503 | 33.85 | 5.17 | 82.64 | 81.58 | 82.52 | 80.73 |
| 11B | 3,087,889 | 1,220,072 | 39.51 | 5.16 | 83.36 | 83.22 | 83.23 | 81.51 |
| 11C | 3,092,880 | 1,161,890 | 37.57 | 5.14 | 83.32 | 81.66 | 83.16 | 81.53 |
| 11D | 2,935,326 | 920,488 | 31.36 | 5.38 | 83.63 | 77.19 | 83.26 | 81.89 |
| 11E | 2,924,699 | 1,117,030 | 38.19 | 5.11 | 83.47 | 82.88 | 83.30 | 81.46 |
| 11F | 2,770,868 | 1,066,477 | 38.49 | 5.15 | 83.88 | 82.29 | 83.80 | 82.33 |

The ratio is the number of observed CpGs divided by the reference count. Mean depth is reported per observed site. Site means assign equal weight to each call. Depth weighting uses all observations or caps the weight at ten per site. The final column gives the percentage of observed sites with methylation ≥80%.

##### Influence of depth on chromosome 3F

Sites with ≥20 observations represented 0.49% of calls and 21.76% of total depth. Their depth-weighted methylation averaged 3.16%. All chromosome means include CpGs irrespective of gene annotation.

### Table S12B. Leaf CpG methylation by genomic feature

#### Gene compartments and flanking regions

| Feature | Eligible intervals | CpG observations | Mean methylation (%) |
|---|---|---|---|
| 5′ UTR | 17,268 | 201,208 | **16.80** |
| 3′ UTR | 15,375 | 162,805 | **29.11** |
| Exon | 96,097 | 2,702,561 | **37.43** |
| Coding sequence | 92,999 | 2,276,934 | **40.34** |
| Gene body | 103,234 | 5,686,091 | **53.75** |
| Downstream (2 kb) | 102,187 | 3,274,372 | **61.83** |
| Upstream (2 kb) | 101,879 | 3,283,699 | **63.41** |
| Intron | 58,459 | 2,756,049 | **68.64** |

Of 249,222 retained models, 103,234 gene bodies (41.42%) met the five-CpG threshold. Each gene can contribute observations to each compartment. A gene may qualify in one compartment and fail the threshold in another.

#### Transposable elements

| Feature | Eligible intervals | CpG observations | Mean methylation (%) |
|---|---|---|---|
| Helitron | 15,777 | 181,278 | **85.83** |
| TIR | 230,333 | 3,992,367 | **86.64** |
| SINE | 46,380 | 419,596 | **87.36** |
| TRIM | 7,023 | 76,633 | **87.61** |
| LINE | 74,155 | 1,279,691 | **87.67** |
| LARD | 294,034 | 5,179,757 | **89.72** |
| MITE | 34,332 | 398,423 | **90.49** |
| Copia | 550,306 | 10,791,731 | **90.80** |
| Other TEs | 336,306 | 8,184,215 | **91.51** |
| Gypsy | 1,002,446 | 24,956,321 | **91.58** |

Of 12,431,483 annotated TE intervals, 2,591,092 (20.84%) qualified. TE assignments and CpG calls were retained independently of the gene-model filter.

#### How the means were calculated

Each CpG observation contributed equally to the mean of its class. Counts include observations in overlapping annotations. The five models in Table S12C were excluded only from gene-associated summaries and gene-density calculations. CpGs in overlapping retained features remained eligible.

#### Table S12C. Gene models excluded from the methylation analysis

| Gene model | Chr. | Start (bp) | End (bp) | Span (bp) | CpG observations |
| --- | --- | --- | --- | --- | --- |
| hapAG00000022186 | 7A | 13,408,374 | 37,689,825 | 24,281,452 | 160,790 |
| hapBG00000053380 | 2B | 49,123,697 | 88,560,831 | 39,437,135 | 264,143 |
| hapBG00000016430 | 8B | 9,040,077 | 140,226,445 | 131,186,369 | 839,199 |
| hapCG00000028578 | 8C | 20,117,910 | 100,796,863 | 80,678,954 | 588,853 |
| hapCG00000029564 | 8C | 48,728,568 | 90,608,406 | 41,879,839 | 299,017 |

Coordinates are one-based and inclusive. CpG counts refer to unfiltered gene bodies. The five records accounted for 2,152,002 of 7,838,093 observations (27.46%). Overlapping gene bodies can share CpGs.

##### Structural observations

On 8B, four transcripts of hapBG00000016430 mapped near 9.04 Mb and the fifth near 140.23 Mb. Each 8C record grouped two widely separated single-exon transcripts. No transcript bridged the two positions of any of these three models.

The annotated transcripts on 7A and 2B contained putative introns of 24,273,977 and 39,433,759 bp, respectively. Both records carried the GFF3 attribute pseudo=yes. Their exclusion reflects uncertainty in the annotated spans. The supporting splice junctions were not independently verified.

#### Table S12D. Sensitivity of feature means to gene-model inclusion

| Feature | Filtered mean (%) | All models mean (%) | Difference (pp) | Excluded CpG observations |
| --- | --- | --- | --- | --- |
| 5′ UTR | **16.80** | 16.80 | 0.006 | 16 |
| 3′ UTR | **29.11** | 29.18 | 0.066 | 179 |
| Exon | **37.43** | 37.44 | 0.006 | 320 |
| Coding sequence | **40.34** | 40.34 | 0.001 | 52 |
| Gene body | **53.75** | 63.28 | 9.529 | 2,152,002 |
| Downstream (2 kb) | **61.83** | 61.83 | 0.001 | 169 |
| Upstream (2 kb) | **63.41** | 63.41 | 0.001 | 54 |
| Intron | **68.64** | 71.27 | 2.629 | 424,680 |

The filtered analysis is the primary analysis. Differences are means with all models minus filtered means, in percentage points (pp), calculated before rounding. Each class was summarised from interval means weighted by its CpG observation counts.

##### Separate effects of the two types of excluded model

| Models omitted | Gene bodies (%) | Introns (%) |
| --- | --- | --- |
| Three models on 8B and 8C | 56.16 | 71.27 |
| Two models on 7A and 2B | 61.84 | 68.64 |

### Table S12E. Regional methylation and chromosome similarity

#### Correlations between methylation and genome composition

| Comparison | Windows | TE, filtered | TE, all | Genes, filtered | Genes, all |
| --- | --- | --- | --- | --- | --- |
| Pooled | 82,648 | 0.768605 | 0.768605 | −0.716790 | −0.716792 |
| Chromosome centred | 82,648 | 0.766307 | 0.766307 | −0.714223 | −0.714225 |
| Depth and count | 82,648 | 0.765980 | 0.765980 | −0.713383 | −0.713385 |
| Fully adjusted | 82,648 | 0.453304 | 0.453304 | −0.236424 | −0.236432 |
| Fully adjusted, strict | 29,832 | 0.502496 | 0.502481 | −0.248653 | −0.248664 |

TE and Genes refer to TE coverage and gene density. Filtered estimates exclude the five models in Table S12C. Restoring the models added one gene start to each of five windows, with no change in methylation or TE coverage. Full models adjust for CpG depth, CpG count and the other genomic variable after chromosome centring.

#### Mean correlations between regional profiles in 50 segments

| Group | Raw r homologues | Raw r other pairs | Residual r homologues | Residual r other pairs |
| --- | --- | --- | --- | --- |
| 1 | 0.977 | 0.753 | 0.645 | 0.188 |
| 2 | 0.811 | 0.743 | 0.177 | 0.180 |
| 3 | 0.976 | 0.763 | 0.680 | 0.229 |
| 4 | 0.915 | 0.590 | 0.353 | −0.057 |
| 5 | 0.937 | 0.668 | 0.533 | 0.206 |
| 6 | 0.977 | 0.515 | 0.798 | 0.146 |
| 7 | 0.950 | 0.750 | 0.467 | 0.185 |
| 8 | 0.927 | 0.776 | 0.424 | 0.231 |
| 9 | 0.978 | 0.773 | 0.667 | 0.291 |
| 10 | 0.915 | 0.770 | 0.641 | 0.273 |
| 11 | 0.962 | 0.750 | 0.750 | 0.284 |
| Overall | 0.93861 | 0.71375 | 0.55768 | 0.19598 |
| All models | 0.93861 | 0.71375 | 0.55766 | 0.19597 |

Each group contributes 15 homologous pairs. Other pairs compare chromosomes in that group with chromosomes from different groups and different sets. Overall means use 165 and 1,650 distinct pairs, respectively. The last row restores the five models for comparison.

Residual profiles account for TE coverage, gene density, mean depth and observed CpG count. Two-sided permutation tests of the raw and residual contrasts each gave $P = 0.00001$ with and without the five models (99,999 permutations within chromosome sets).

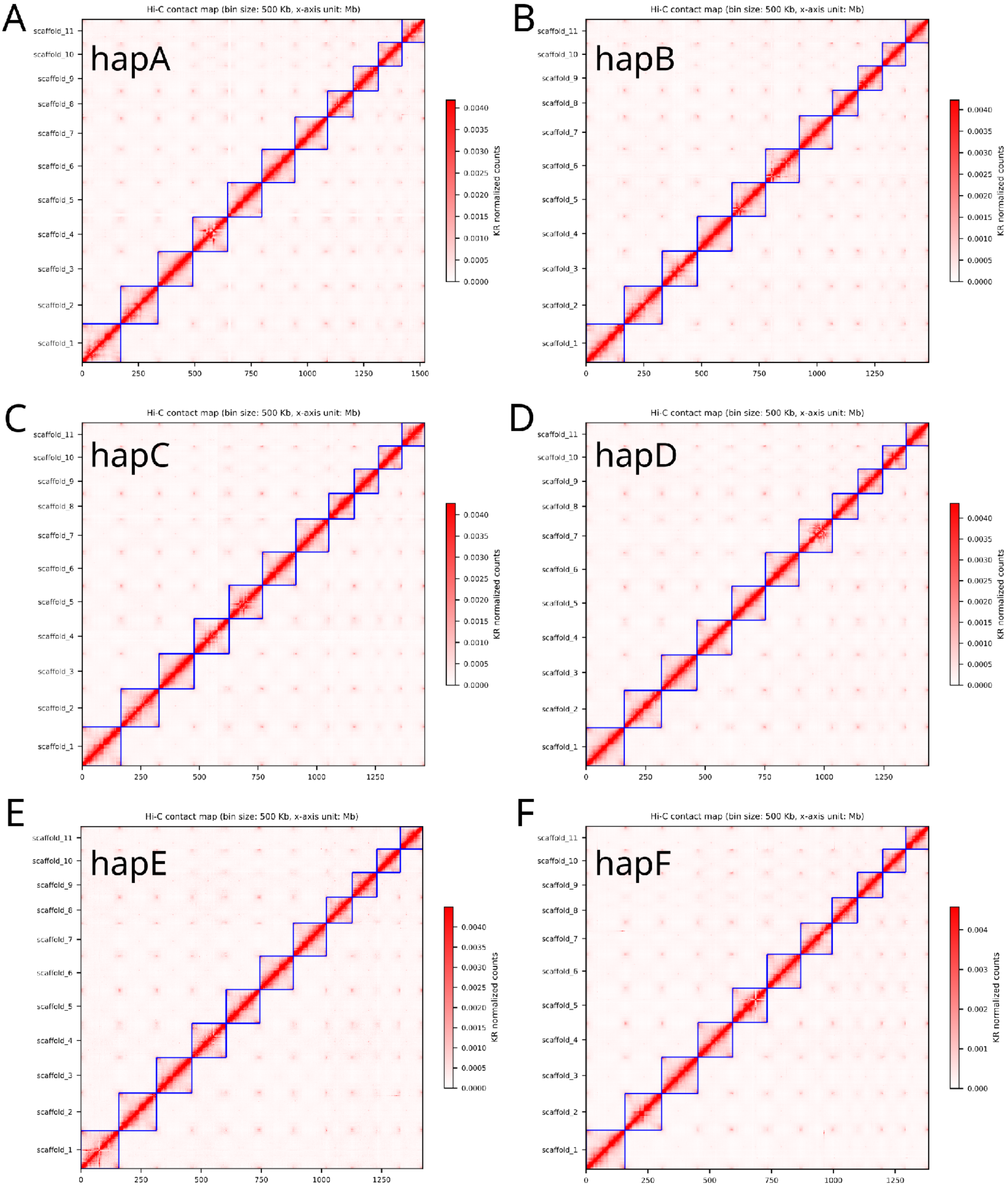


**Figure S1. Proximity-ligation contact maps of the six chromosome sets of *Psychotria viridis*.** Panels A–F correspond to hapA–hapF, each comprising 11 chromosomes. Maps use 500-kb bins and Knight–Ruiz-normalised counts. Blue outlines, where present, mark scaffold boundaries. Scaffold identifiers, orientations and colour scales follow each original map. A–F are chromosome-set labels, without an assignment to ancestral parental subgenomes.

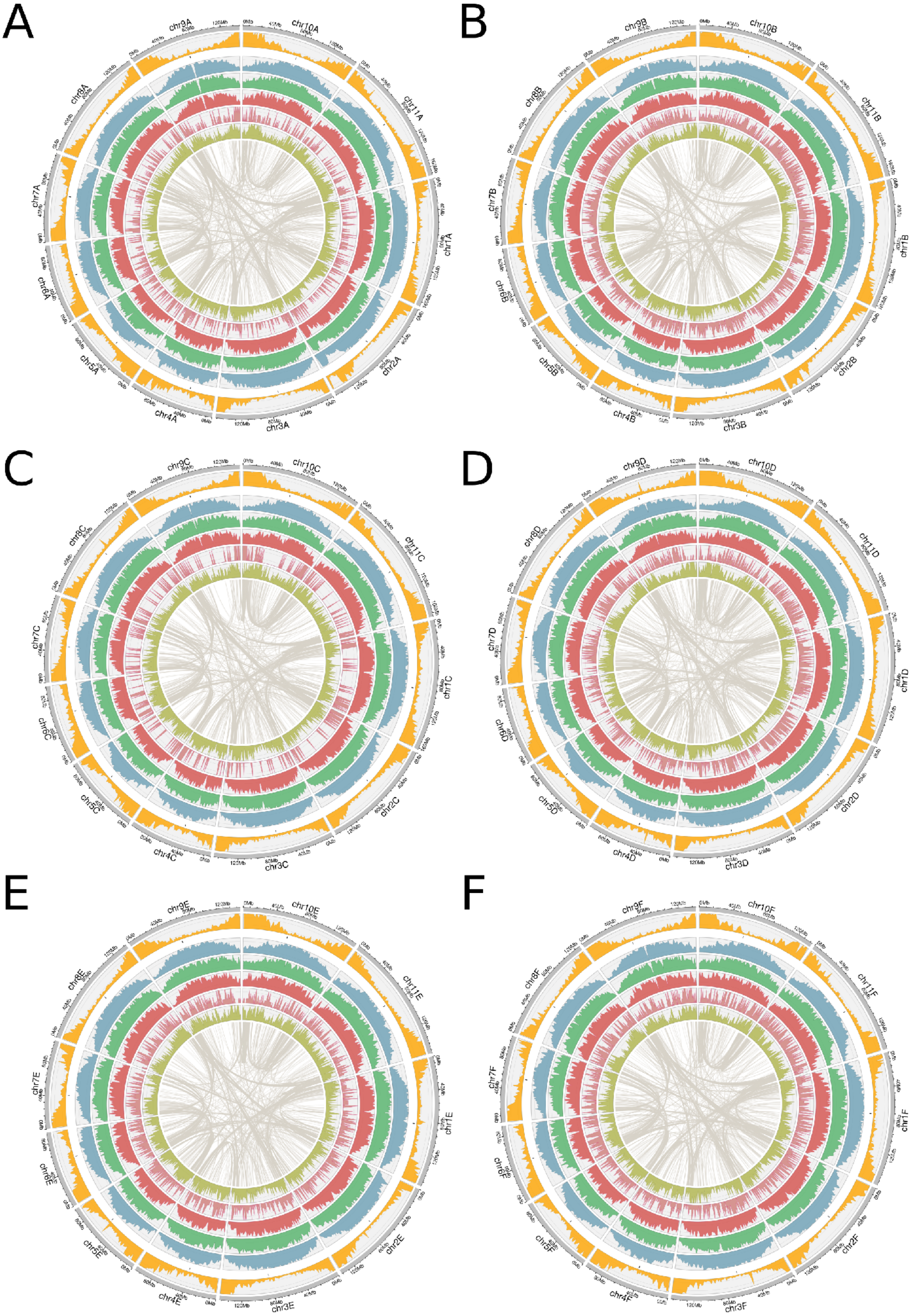


**Figure S2. Circular representations of the six chromosome sets of *Psychotria viridis*.** Each contains 11 chromosomes. From inner to outer, tracks represent genes, LTR/*Copia*, LTR/*Gypsy*, LINE, TIR and Helitron elements. Internal grey links connect intragenomic collinear gene pairs within syntenic blocks. A–F are assembly chromosome-set labels.

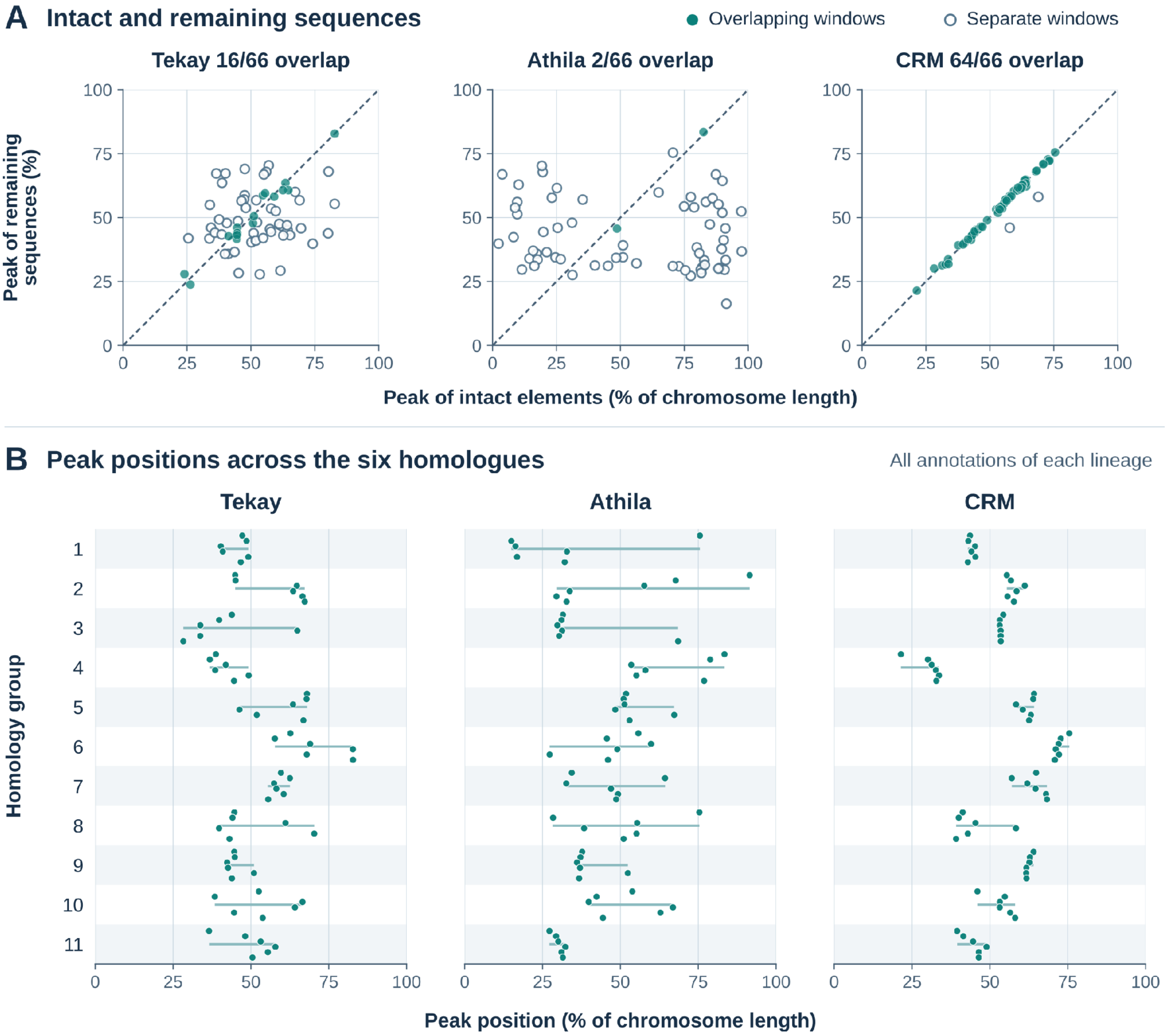


**Figure S3. Positions of peak coverage for three *Gypsy* lineages in *Psychotria viridis*. (A)** Each point represents one chromosome. The axes show the centres of the 5-Mb windows with the highest coverage of intact elements and of the remaining sequences of the same lineage. Filled circles indicate overlapping windows. The dashed line marks identical peak positions. **(B)** Peak positions based on all annotations of each lineage. Within each homology group, the six points represent homologues A–F from top to bottom. Horizontal lines span the minimum and maximum positions. Both panels use relative chromosome positions in the assembly orientation.

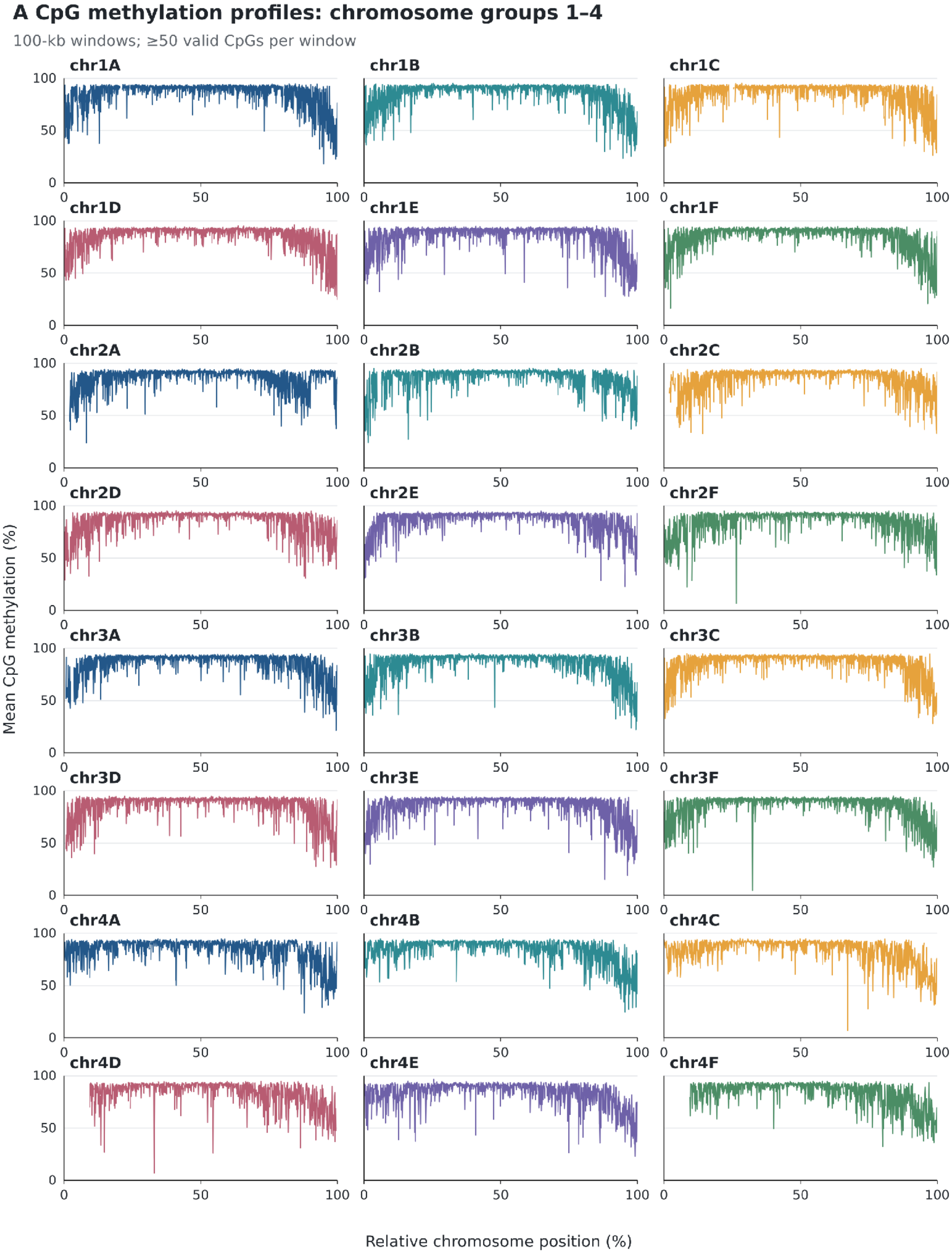


**Figure S4A. Regional leaf CpG methylation in *Psychotria viridis*.** Homology groups 1–4. Curves show 100-kb windows with ≥50 observed CpGs at a minimum depth of four, plotted against relative chromosome position. Homologues A–C occupy the first row within each group and D–F the second.

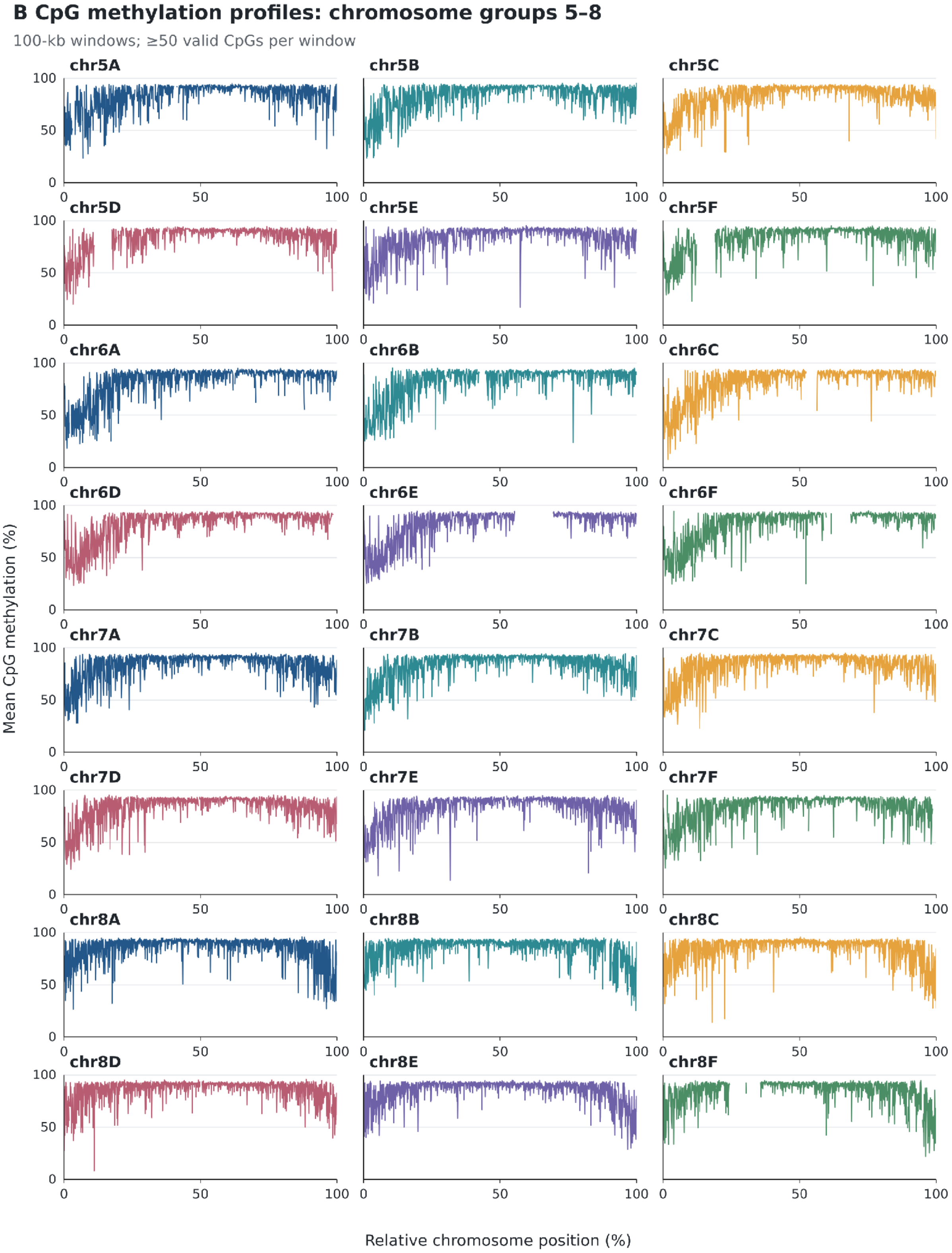


**Figure S4B. Regional leaf CpG methylation in *Psychotria viridis*.** Homology groups 5–8. Curves show 100-kb windows with ≥50 observed CpGs at a minimum depth of four, plotted against relative chromosome position. Homologues A–C occupy the first row within each group and D–F the second.

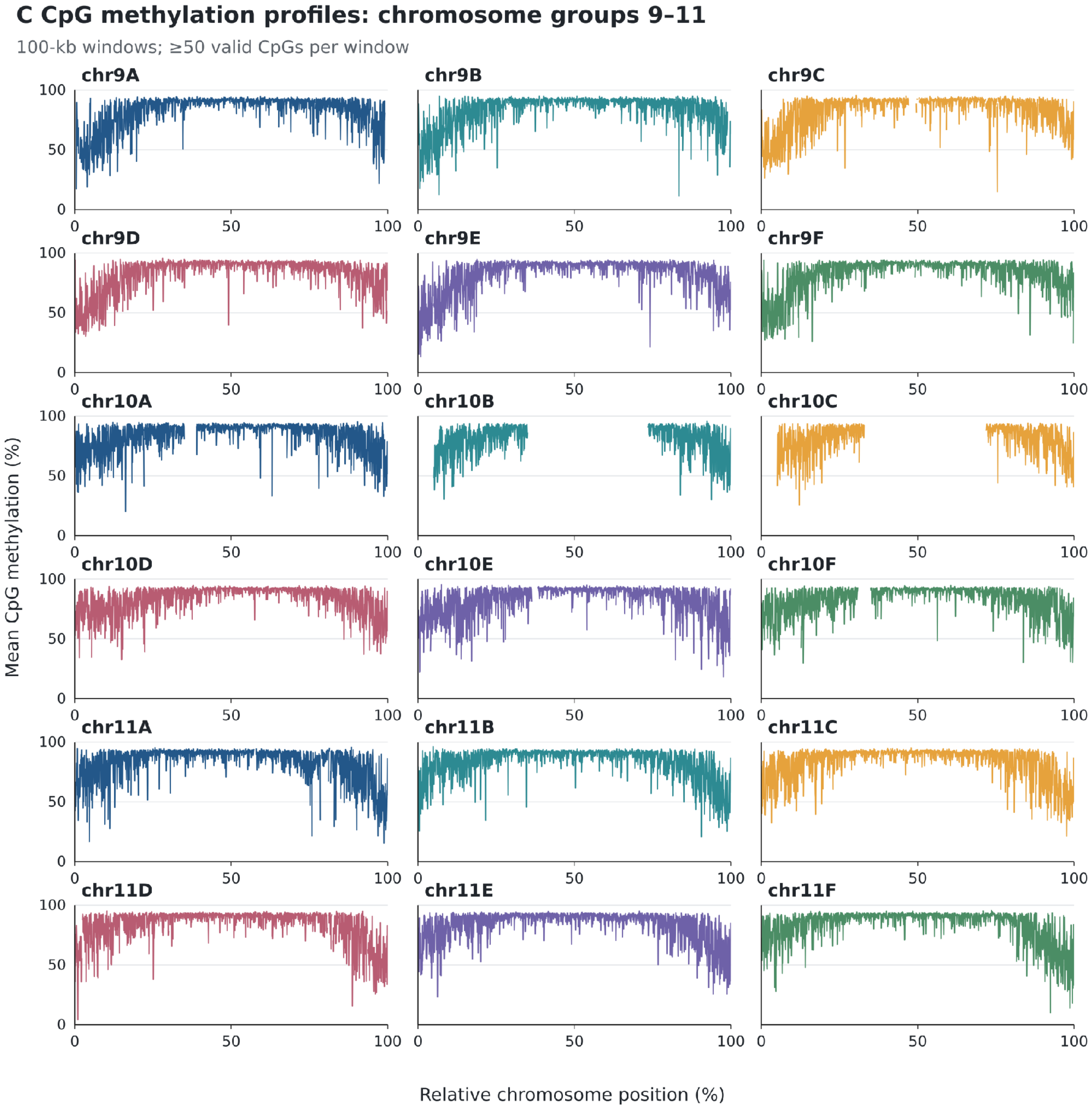


**Figure S4C. Regional leaf CpG methylation in *Psychotria viridis*.** Homology groups 9–11. Curves show 100-kb windows with ≥50 observed CpGs at a minimum depth of four, plotted against relative chromosome position. Homologues A–C occupy the first row within each group and D–F the second.

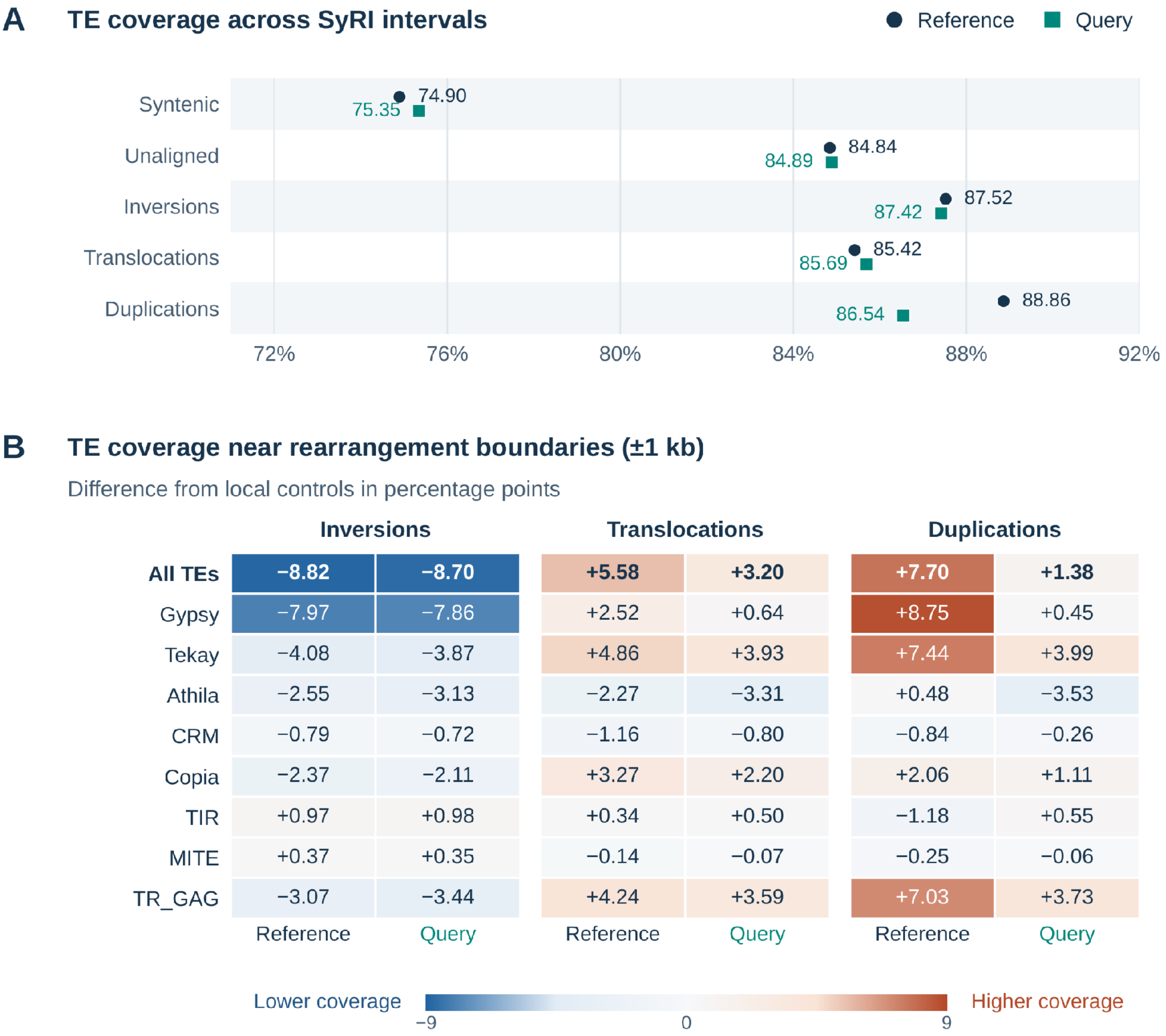



| | Inversions | | Translocations | | Duplications | |
|---|---|---|---|---|---|---|
| | Reference | Query | Reference | Query | Reference | Query |
| **All TEs** | **−8.82** | **−8.70** | **+5.58** | **+3.20** | **+7.70** | **+1.38** |
| Gypsy | −7.97 | −7.86 | +2.52 | +0.64 | +8.75 | +0.45 |
| Tekay | −4.08 | −3.87 | +4.86 | +3.93 | +7.44 | +3.99 |
| Athila | −2.55 | −3.13 | −2.27 | −3.31 | +0.48 | −3.53 |
| CRM | −0.79 | −0.72 | −1.16 | −0.80 | −0.84 | −0.26 |
| Copia | −2.37 | −2.11 | +3.27 | +2.20 | +2.06 | +1.11 |
| TIR | +0.97 | +0.98 | +0.34 | +0.50 | −1.18 | +0.55 |
| MITE | +0.37 | +0.35 | −0.14 | −0.07 | −0.25 | −0.06 |
| TR_GAG | −3.07 | −3.44 | +4.24 | +3.59 | +7.03 | +3.73 |



**Figure S5. Transposable element coverage across structural variants and their boundaries in *Psychotria viridis*. (A)** Percentage of each SyRI interval class covered by transposable elements (TEs). **(B)** Mean TE coverage within ±1 kb of both boundaries of each rearrangement, expressed as the difference in percentage points from 100 locally shifted controls on the same chromosome. Positive values indicate higher coverage near the observed boundaries. Results were pooled across five comparisons (A–B to E–F) and calculated separately for reference and query sequences. Duplications were evaluated on the side carrying the additional copy. Chromosome 10E was excluded on the affected side because its length differed by 200 bp between assemblies. For translocations ≥100 kb, differences in total TE coverage were −10.89 percentage points on the reference side (69 intervals) and −10.04 on the query side (72 intervals).

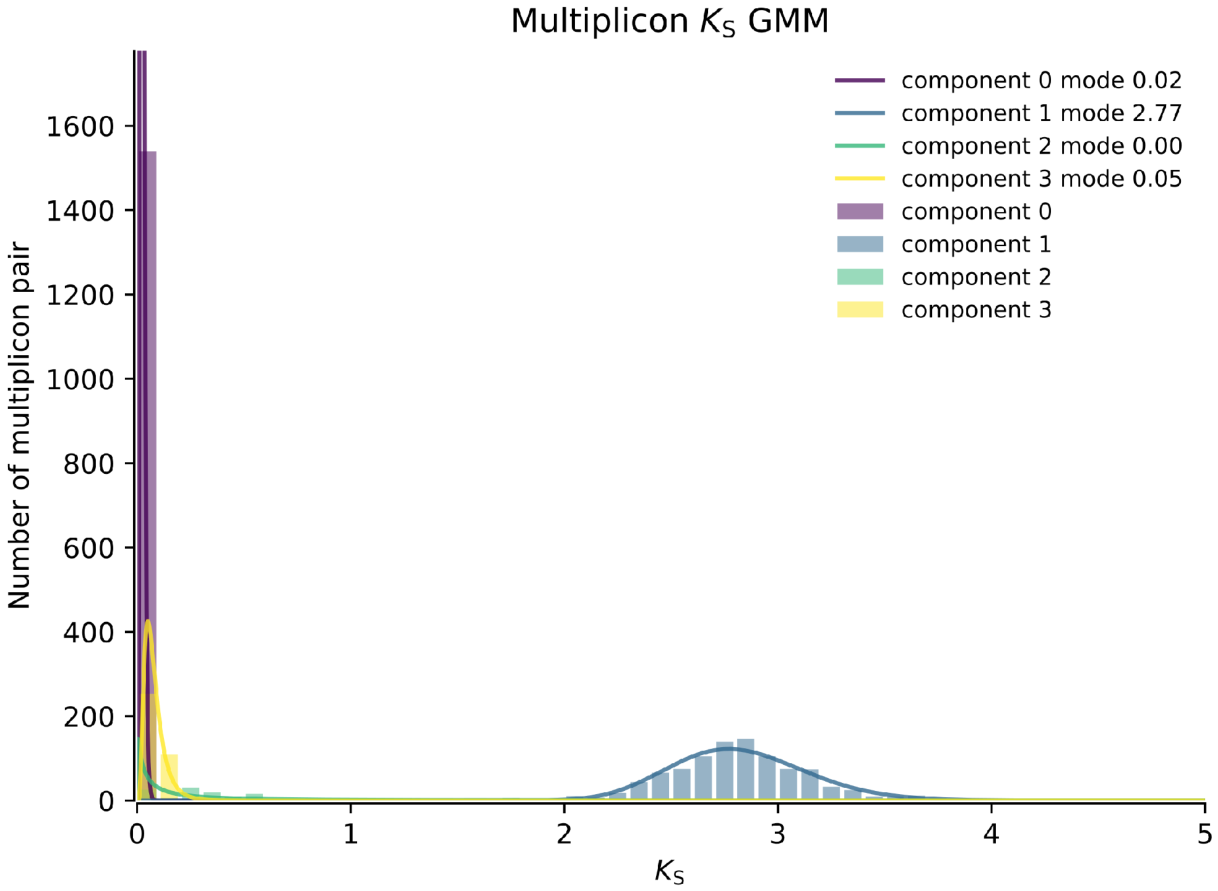


**Figure S6. Gaussian mixture fit to log-transformed CODEML block medians in *Psychotria viridis*.** The recent component had a mode of $Ks = 0.0187$. Four components gave the lowest BIC among models with one to four components fitted to 3,017 block medians. The component count does not estimate the number of genome duplications.

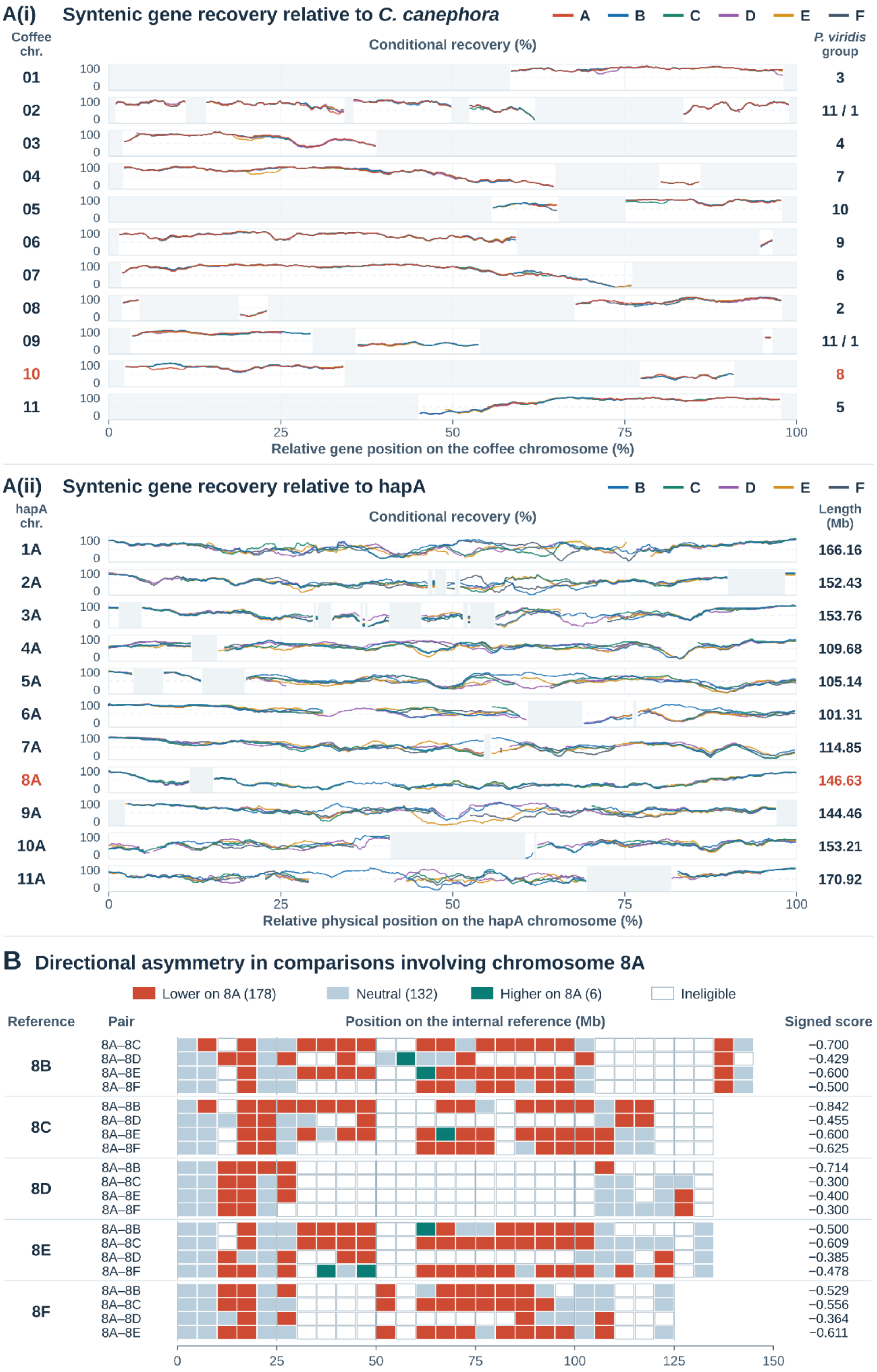


**Figure S7. Regional variation in syntenic gene recovery among homologues of *Psychotria viridis*. A(i)** Conditional recovery on A–F along *Coffea canephora* chromosomes in 100-gene windows at 10-gene intervals. The axis shows relative gene position. Numbers on the right identify *P. viridis* groups in order along each chromosome. **A(ii)** Recovery on B–F along hapA chromosomes in 5-Mb windows at 500-kb intervals. The axis shows relative physical position. Lengths appear on the right. Colours identify targets, gaps indicate missing estimates and grey shading marks regions without eligible profiles. Red labels link coffee chromosome 10 to group 8. **B** Recovery on 8A relative to each of 8B–F in non-overlapping 5-Mb windows along each remaining reference homologue. Orange and teal indicate lower and higher recovery on 8A, respectively. Blue-grey denotes neutral windows ($|D| \leq 0.05$) and white cells are ineligible. Counts refer to window comparisons. Negative scores indicate that more windows favoured the other homologue.

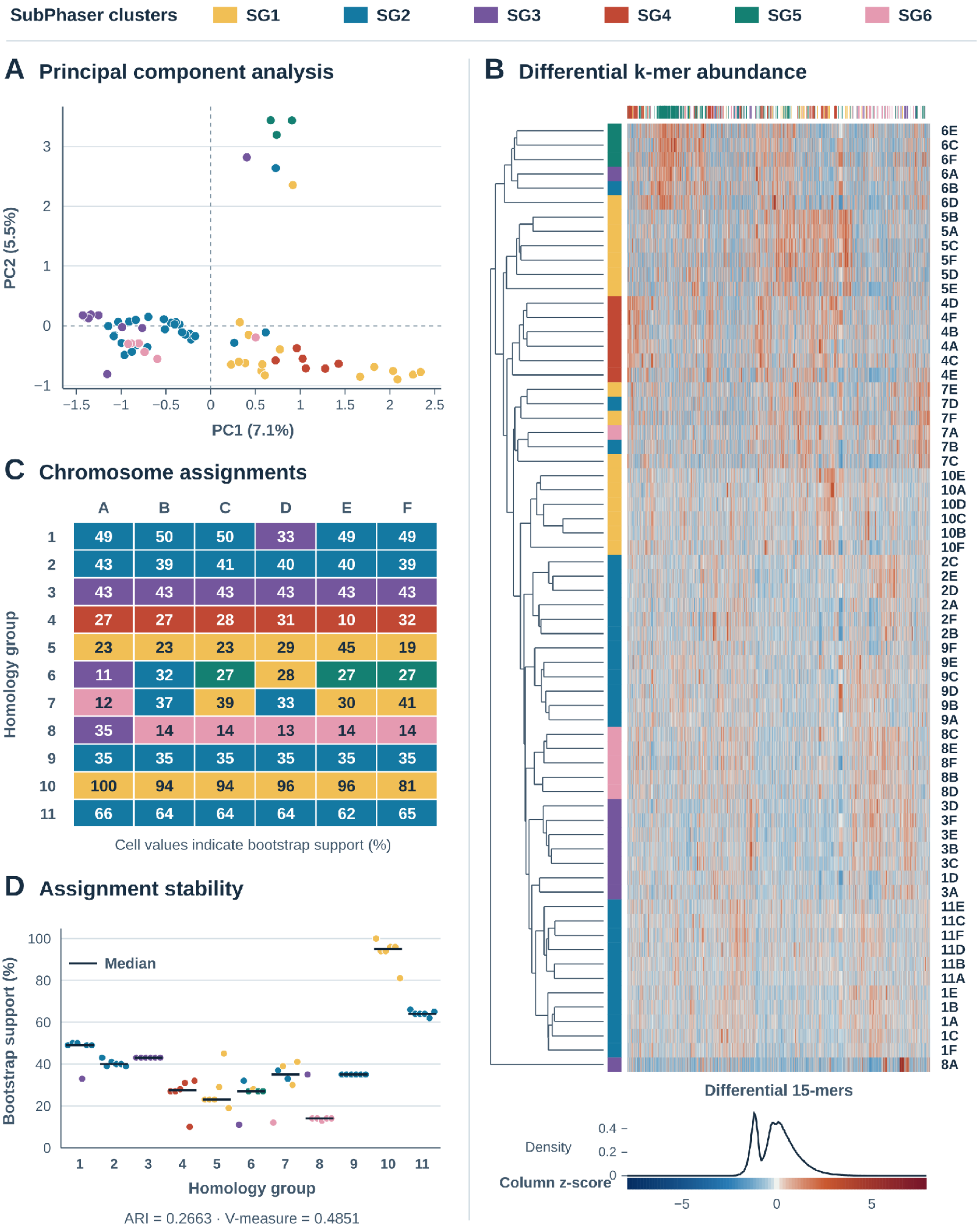



| | A | B | C | D | E | F |
|---|---|---|---|---|---|---|
| 1 | 49 | 50 | 50 | 33 | 49 | 49 |
| 2 | 43 | 39 | 41 | 40 | 40 | 39 |
| 3 | 43 | 43 | 43 | 43 | 43 | 43 |
| 4 | 27 | 27 | 28 | 31 | 10 | 32 |
| 5 | 23 | 23 | 23 | 29 | 45 | 19 |
| 6 | 11 | 32 | 27 | 28 | 27 | 27 |
| 7 | 12 | 37 | 39 | 33 | 30 | 41 |
| 8 | 35 | 14 | 14 | 13 | 14 | 14 |
| 9 | 35 | 35 | 35 | 35 | 35 | 35 |
| 10 | 100 | 94 | 94 | 96 | 96 | 81 |
| 11 | 66 | 64 | 64 | 64 | 62 | 65 |

**Figure S8. SubPhaser analysis of repetitive sequence composition and chromosome clustering in *Psychotria viridis*. (A)** Principal component analysis of differential 15-mer abundance across the 66 chromosomes. **(B)** Hierarchical clustering of chromosomes based on standardised differential k-mer abundance. **(C)** Chromosome assignments across the 11 homology groups and six homologous copies (A–F). Colours indicate the six inferred clusters (SG1–SG6), and cell values represent bootstrap support (%). **(D)** Distribution of bootstrap support across homology groups based on 1,000 replicates with 50% k-mer resampling. Black horizontal lines indicate medians. The adjusted Rand index (ARI) and V-measure summarise cluster agreement. SG labels identify inferred clusters without implying distinct parental origins.
